# Strain level diagnostics of a key forest pathogen from complex environmental DNA samples at scale

**DOI:** 10.64898/2026.12.15.774384

**Authors:** Zhenyan Luo, Nigel Heng, Kelly Hill, Mareike Moeller, Yapeng Lang, Ashley Jones, Daniele Giblot-Ducray, Nicole Thompson, Jamus Stonor, Andrew Baker, Paul Coldrey, Thaís R. Boufleur, Lilana McKee, Peri A Tobias, Rohan Kimber, Benjamin Schwessinger

**Author notes:** Contributed equally; co-first authors (Zhenyan Luo, Nigel Heng).

## Abstract

Environmental DNA (eDNA) based detection is an emerging tool to identify pathogens that are dispersed via airborne particles including fungal spores. Most current eDNA approaches focus on the detection of a specific pathogen species and do not differentiate between pathogen lineages of biosecurity concern. Here we report on a large-scale proof-of-concept eDNA pathogen monitoring network that combined quantitative pathogen detection with strain level diagnostics. Our study was tested on the fungal pathogen *Austropuccinia psidii* that infects trees in the Myrtaceae family, and classed as a key threatening disease to Australian native flora. The primary transmission route of *A. psidii* is through airborne spores capable of travelling long distances, potentially over thousands of kilometers via dynamic atmospheric pathways. We deployed cutting edge fully automated cyclone samplers in nine Botanical Gardens across Australia to sample airborne particles, focusing on fungal spores. Samples were first screened by quantitative PCR (qPCR) to confirm the presence and quantity of *A. psidii*. Those exceeding a defined *A. psidii* quantity were PCR amplified and sequenced with Oxford Nanopore Technologies and analyzed with a strain-level diagnostic pipeline.

A total of 2380 spatiotemporal samples were collected and analyzed for the presence of *A. psidii* resulting in 350 detections in five of the nine monitored Botanic Gardens. Of these 136 samples underwent detailed strain level diagnostic analysis with 88 being sequenced and 22 obtaining a strain-level diagnostic classification. Results from the study samples confirmed the presence of the pandemic biotype of *A. psidii*, with no other exotic strains being detected.

Our study exemplifies the challenges to implement strain level diagnostics on eDNA at scale while highlighting the value of eDNA-based approaches for pathogen detection in a biosecurity setting and where understanding dynamic distribution is paramount.

## 1 Introduction

Environmental DNA (eDNA), the genetic material organisms shed into the environment, has proven effective and sensitive for quantifying biodiversity and identifying endangered or invasive species (1–4). Species detections from substrates like soil and water have dominated eDNA research. In recent years, airborne eDNA has emerged as a promising tool for capturing a diverse array of organic materials from microorganisms to fragments of plants and animals, and notably fungal spores and plant pollen (5). As air carries these particles across the landscape, airborne eDNA analysis has been applied in a range of fields, particularly pathogen surveillance (6).

Plant diseases can be caused by airborne spores, such as urediniospores of rust fungi (Pucciniales), that can rapidly spread by wind or water to infect healthy plants over long distances, causing damage to ecosystems and agriculture (7). The myrtle rust fungus (*Austropuccinia psidii*) has urediniospores roughly 18–26 × 15–23 μm and is a biotrophic pathogen which can cause rust disease on susceptible plant species in the Myrtaceae family (8). South America is the native origin and center of genetic diversity for *A. psidii*, where there are multiple host-associated strains, each highly specialized to its original hosts including: one lineage that infects guava (*Psidium guajava*) (9), and another that infects rose apple (*Syzygium jambos*) and eucalypts (*Eucalyptus spp*.) (10, 11). The pandemic strain (also known as biotype) has a much broader less defined host range and has the capacity to infect over 480 species within the Myrtaceae family (12, 13). This highly polyphagous pandemic strain of *A. psidii* has spread around the globe the last 20 years and arrived to Australia in 2010 (14). Although it being the only strain currently present in Australia, other exotic strains of *A. psidii* with potentially different host ranges, are raising concern. Their incursions into Australia could cause more severe ecological and economic impacts. Hence these exotic *A. psidii* strains have been listed as national priority plant pests by the Australian government (15).

Spore morphologies are not easily distinguishable between different *A. psidii* strains and disease symptoms are specific to host species not pathogen strains, therefore variants cannot be reliably differentiated by visual inspection (8). Reliable discrimination of strains therefore depends on DNA-based diagnostics. While strain-level diagnosis has been achieved from infected plant material for *Puccinia striiformis* f .sp. *tritici* (16), *Puccinia graminis* f. sp. *tritici* (17), and *A. psidii* (18), no study has yet combined airborne eDNA sampling with strain-level diagnosis for early detection of exotic pathogen strains.

Air sampling devices are used routinely in the investigations of airborne pathogens, and can be divided broadly into two types – passive and volumetric (or active) (19), a detailed explanation of these spore-trap types is provided in a recent review (6). In this study, we employed active air samplers (DXE-1700, Data Effects, Adelaide, Australia), which are high-volume cyclone samplers ideally suited for the efficient collection of airborne fungal spores (size range 5–150 µm), which may occur as rare influxes (20).

These active mechatronic samplers are designed for intuitive interaction by non-specialists and utilizes sensor-driven operations for consistent and informative sample collection. The DXE-1700 can be used for regular, unattended collection of airborne eDNA at fixed intervals over extended periods without daily attendance by an operator.

Botanic Gardens provide a unique opportunity for surveillance of emerging plant diseases because they combine extensive and diverse living collections along with expertise in plant health monitoring. Many Botanic Gardens maintain threatened, rare and geographically diverse Myrtaceae species and are recognized internationally as important sentinel sites for detecting novel biotic threats (21, 22). In Australia, Botanic Gardens play a significant role in monitoring the impacts of myrtle rust on susceptible hosts and contribute to the conservation of threatened species through living collections, seed banking and *ex situ* conservation programs (21, 22). Integrating airborne pathogen surveillance into these existing monitoring activities has the potential to provide an early warning system for pathogen movement, complement disease observations on sentinel plants, and generate epidemiological data that support long-term conservation planning. Furthermore, linking airborne detections with environmental and climatic observations may improve understanding of factors influencing pathogen dispersal, establishment and disease risk across diverse Australian environments.

This study was aimed at detection of *A. psidii* followed by strain level diagnostics from airborne eDNA samples (Fig. 1). Automated air samplers were deployed across nine Botanic Gardens across Australia and samples were screened by qPCR to detect and quantify *A. psidii*. Samples exceeding a defined DNA-copy threshold were amplified with diagnostic primers targeting seven strain-level-informative markers and sequenced using long-read Oxford Nanopore Technologies (ONT) (16). By optimizing PCR runs, we significantly improved the amplicon yield. Clustering reads into consensus amplicon sequences further reduced the challenges related to high cycle number PCRs required for successful amplification and ONT sequencing from highly complex eDNA samples. Overall, our work demonstrates a reliable strain-level diagnosis of *A. psidii* directly from airborne eDNA and provides a framework for biosecurity assays of other airborne pathogens.

**Fig 1.**
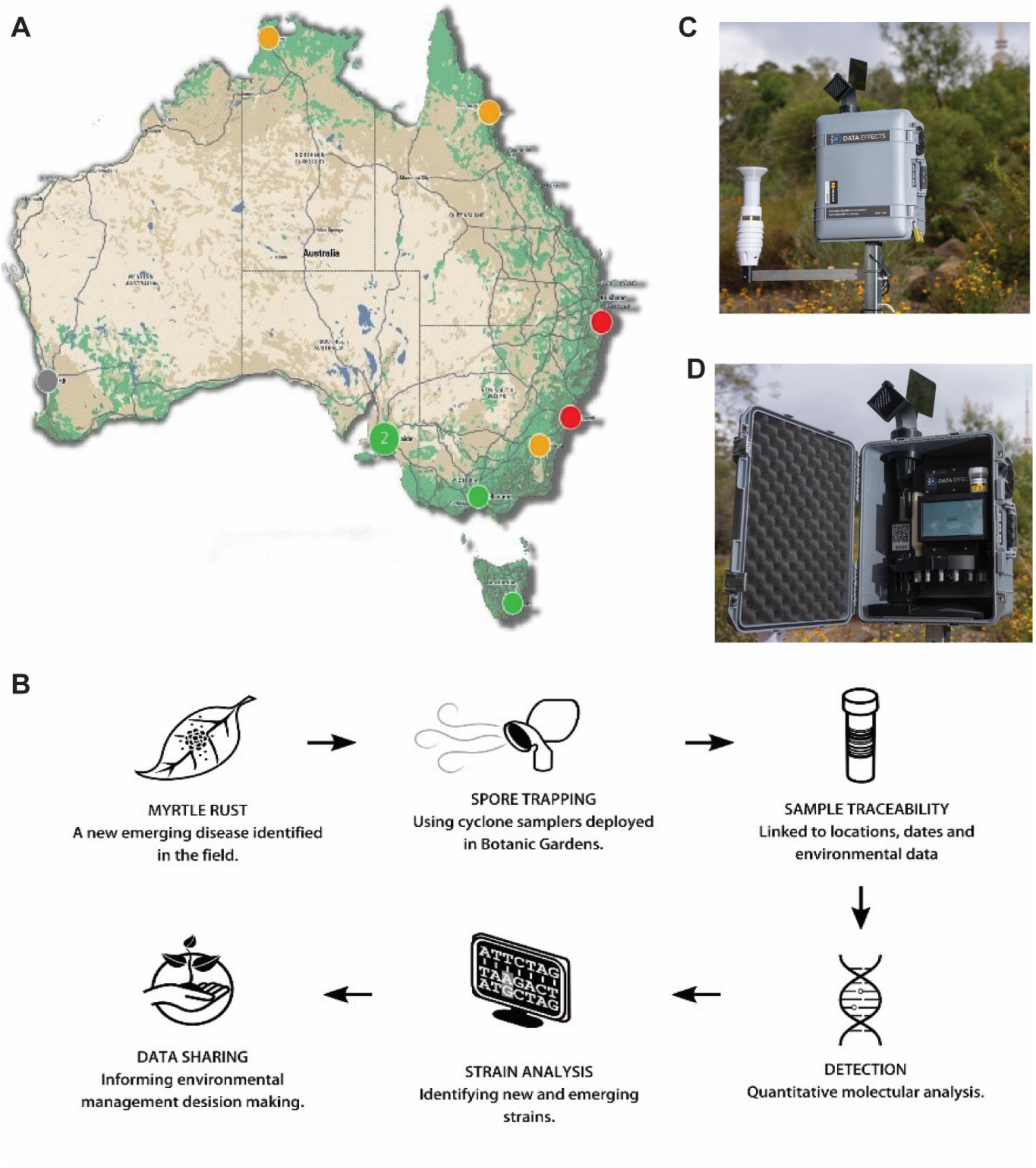
Workflow of sample collection and analysis from the national network of DXE-1700 air samplers deployed to nine Botanic Gardens around Australia. (A) The airborne myrtle rust monitoring network collected 2,380 samples and reported 352 detections of *Austropuccinia psidii* within five Botanic Gardens on the north and east coast of Australia (red and orange markers). Green markers indicate no detections, grey marker indicates where data was not shown until biosecurity protocols had been addressed. (B) Workflow of sample collection and analysis. (C) Photograph of the DXE-1700 air sampler (outside). (D) The DXE-1700 air sampler (inside).

## 2 Methods

### 2.1 Sample handling

The project team worked with each Botanic Garden to determine infrastructure requirements for air sampler deployment and provided installation instructions, component lists, and video guides. Sites were selected based on open-air exposure, the presence of target myrtaceous hosts, access to mains power (within 20 m), and security from public tampering. Samples were collected using the DXE-1700, an automated active high-volume cyclonic air sampler designed for the capture of airborne particles, including fungal spores often measured as eDNA (Fig. 1). The sampler intake was positioned approximately 2m from ground level and maintained an airflow rate of approximately 190 L min⁻¹ and using a filter-free sampling architecture in which airborne material is captured directly into 2ml Assembled Graduated Skirted Microtubes & Flat Screw Caps preloaded with glass beads. Full details are provided in the Supplementary Methods.

In collaboration with nine Botanic Gardens across Australia, airborne biota was collected using DXE-1700 air samplers deployed in Darwin, Cairns, Lismore, Sydney, Canberra, Adelaide, Melbourne, Hobart and Perth between 9 May 2025 and 27 March 2026. Participating sites were supplied with pre-barcoded 2 mL collection vials and standardised sampling materials to ensure consistency across the surveillance network. Samplers were capable of being left unattended and maintain automated daily sample collection for up to 13 days, using a rotating carousel system, after which collection vials were replaced by trained garden staff and dispatched to the South Australian Research and Development Institute (SARDI) using prepaid logistics pathways. Sample collection, shipment and laboratory receipt were tracked through a cloud-based data management system (TraceFX), providing end-to-end traceability and linkage of samples to associated metadata, including collection location, sampling period and unique sample identifiers. Samples considered potentially mis-labelled were excluded from subsequent analyses, resulting in a final dataset of 2,380 samples.

After qPCR a subsample (30ul) of the DNA extracts from processed samples were sent to ANU for strain analysis. All meta data associated with sampling events and linked to unique identified barcodes to initial sampling vial, including the pathogen load measured by qPCR, were provided through a secure online portal. A web portal (https://www.sporetracker.com.au/) was developed for outreach and project news, integrating an interactive map of *A. psidii* detections across monitoring sites.

### 2.2 DNA extraction

To evaluate DNA extraction efficiency from spore trap samples, a performance comparison was conducted between the confidential proprietary protocol used by the commercial service from SARDI Molecular Diagnostics (Urrbrae, SA, Australia; Ophel-Keller et al., 2008) and the DNeasy Plant Mini Kit (Qiagen, Hilden, Germany) by comparing assessing quantitative detection of *Puccinia striiformis* f. sp. *tritici* rust spores (See supplementary method). Spore trap samples retrieved from the field were subsequently extracted using the DNA extraction service provided by SARDI Molecular Diagnostics Centre for a better pathogen DNA recovery rate.

### 2.3 Quantification of pathogen load

TaqMan MGB qPCR assays for indicator fungi within the order Xylariales (non-specific), cereal rusts (non-specific) and *A. psidii* were developed and used in this study (Table 1). The cereal rust qPCR assay was designed in a conserved region of the rDNA (5.8s) with the aim to produce a tool to measure the extraction efficiency from cereal rust spores of various DNA extraction methods. The assay was evaluated for sensitivity against a limited number of target species; specificity was only evaluated *in silico*.

**Table 1.**
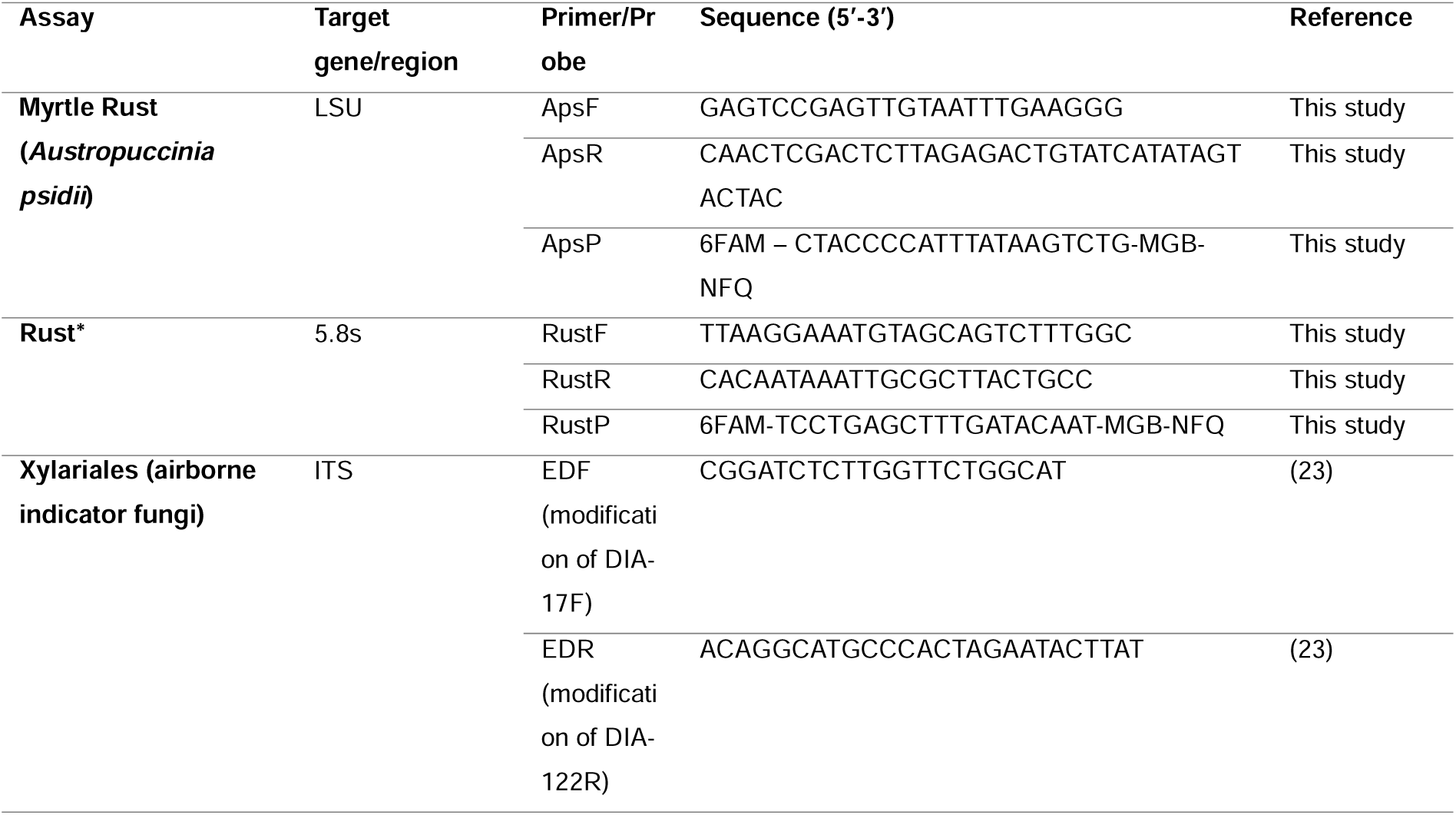
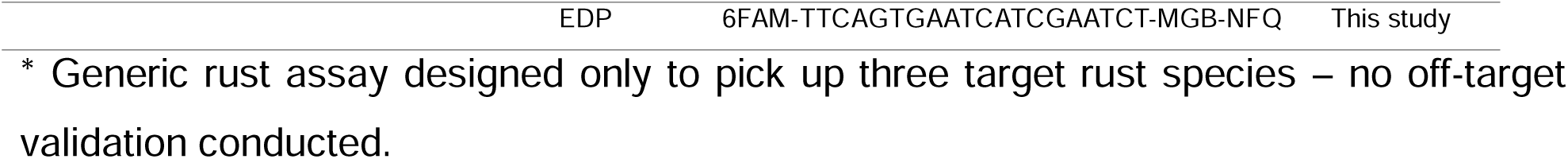
TaqMan MGB assay primers used in this study.

The ‘Xylariales’ qPCR assay was utilized to verify the capture of airborne fungal spores. The assay was adapted from a previously published assay for the detection of Diatrypaceous fungi (23). The modified assay was first evaluated *in silico* using ITS sequences downloaded from GenBank (24) and was subsequently validated *in vitro* for sensitivity and specificity using a selection of target and non-target taxa (Table S1).

The specific TaqMan MGB qPCR assay was designed in the Large ribosomal subunit of *A. psidii* based on the alignment of the target and closely related species sequences available on Genbank (24). The assay region was extracted from the reference genome Au3_v3_hapA (GCA_023105745.2) and closely related BLAST hits extracted from Genbank (24) for further *in silico* validation. Laboratory validation was carried out using available culture collection specimens using target and non-target DNA at 800pg per PCR (Table S2).

All qPCRs were carried out at a final volume of 10ul using the QuantiTect Probe PCR kit (Qiagen) with 400nM forward and reverse primers and 200nM probe. qPCRs were run under the following conditions: 50°C for 2 min; 95°C for 15 min, then 45 cycles of (95°C for 15 s and 60°C for 1 min). Extraction success was monitored using a TaqMan qPCR assay specially designed for the exogenous internal control added at the DNA extraction step (personal communication, SARDI Molecular Diagnostic Centre).

A 10-fold serial dilution of a synthetic oligonucleotide standard ranging from 2 to 2 × 10□ PCR target copies per ul was used to generate a standard curve for each of the TaqMan MGB assays, to confirm linearity and determine efficiency of each test.

### 2.4 *Austropuccinia psidii* strain level diagnostic

We adapted the *A. psidii* strain level diagnostics from our previous publication (18). PCR assays were conducted using a SimpliAmp™ Thermal Cycler (Applied Biosystems). For the HD mating type assay, the first PCR reaction used 4 µL of extracted eDNA as template in a 25 µL Q5 PCR reaction with primers HD1_alt2_fwd (5′-AGTTGATGARGRAGTGGAAG-3′) and HD2_rev_alt (5′-CCARCGATTGACTTGATCACG-3′) (18). This reaction included 5 µL of 5× Q5 reaction buffer, 5 µL of 5× Q5 GC enhancer, 0.25 µL of Bovine Serum Albumin (BSA; 10 mg/mL), 0.5 µL of deoxynucleotide triphosphates (dNTPs; 10 mM), 1.25 µL of each primer (10 µM), and 0.25 µL of Q5 High-Fidelity DNA Polymerase (New England Biolabs), made up to final volume (25 µL) using nuclease-free water. The cycling conditions were an initial denaturation step at 98 °C for 30 s, followed by a touchdown phase of 10 cycles of denaturation at 98 °C for 15 s, annealing at 63 °C (-0.5 °C/cycle starting second cycle) for 15 s, and extension at 72 °C for 60 s, followed by a low-stringency amplification phase of 25 cycles of denaturation at 98 °C for 15 s, annealing at 58 °C for 15 s, and extension at 72 °C for 60 s, with a final extension step at 72 °C for 2 min. The second PCR reaction used 2 µL of 1:10 diluted product from the first PCR as template in a 50 µL reaction. This reaction included 10 µL of 5× Q5 reaction buffer, 10 µL of 5× Q5 GC enhancer, 0.5 µL of Bovine Serum Albumin (BSA; 10 mg/mL), 1 µL of deoxynucleotide triphosphates (dNTPs; 10 mM), 2.5 µL of each primer (10 µM), and 0.5 µL of Q5 High-Fidelity DNA Polymerase, made up to final volume (50 µL) using nuclease-free water. The cycling conditions were the same as the first reaction, except the amplification phase was reduced from 25 to 10 cycles.

For the SOG (single-copy ortholog) assay, the first PCR reaction used 4 µL of extracted eDNA as template in a 50 µL PCR reaction. This reaction included 10 µL of 5× Q5 reaction buffer, 0.5 µL of BSA (10 mg/mL), 1 µL of dNTPs (10 mM), 14.5 µL of a concentrated primer mix of the SOG external primer pairs that achieve the final concentrations listed in (Table 2), and 0.5 µL of Q5 High-Fidelity DNA Polymerase, made up to final volume (50 µL) using nuclease-free water. The cycling conditions were an initial denaturation step at 98 °C for 30 s, followed by a touchdown phase of 10 cycles of denaturation at 98 °C for 15 s, annealing at 71 °C (-0.5 °C/cycle starting second cycle) for 15 s, and extension at 72 °C for 60 s, followed by a low-stringency amplification phase of 25 cycles of denaturation at 98 °C for 15 s, annealing at 66 °C for 15 s, and extension at 72 °C for 60 s, with a final extension step at 72 °C for 2 min. The second PCR reaction used 2 µL of 1:10 diluted product from the first PCR as template in a 25 µL reaction. This reaction included 12.5 µL of Q5 High-Fidelity 2X Master Mix (New England Biolabs), 0.25 µL BSA (10 mg/mL), 7.25 µL of a concentrated primer mix of the SOG internal primer pairs that achieve the final concentrations listed in (Table 2), made up to final volume (25 µL) using nuclease-free water. The cycling conditions were an initial denaturation step at 98 °C for 30 s, followed by a touchdown phase of 5 cycles of denaturation at 98 °C for 15 s, annealing at 69 °C (-1 °C/cycle starting second cycle) for 15 s, and extension at 72 °C for 60 s, followed by a low-stringency amplification phase of 10 cycles of denaturation at 98 °C for 15 s, annealing at 64 °C for 15 s, and extension at 72 °C for 60 s, with a final extension step at 72 °C for 2 min.

**Table 2.**
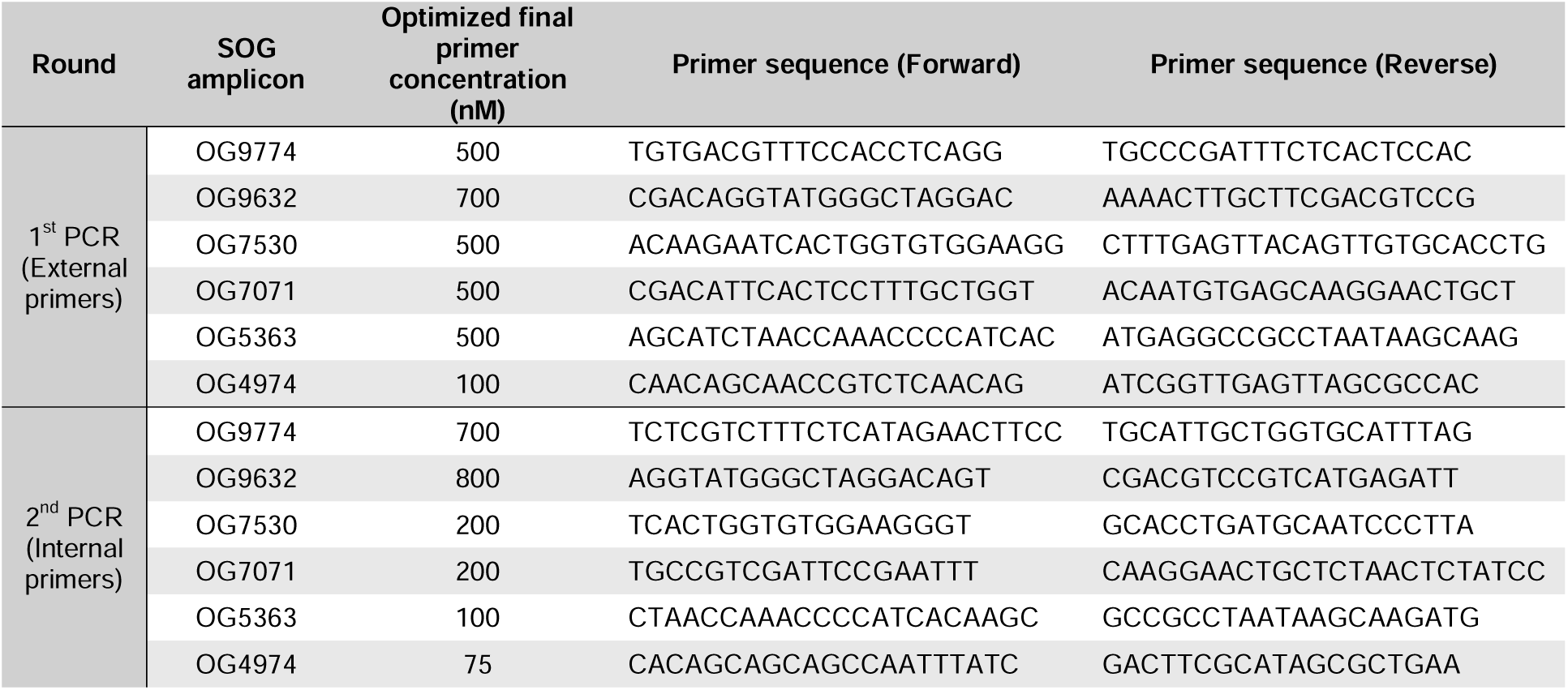
Primer concentration before and after optimization for nested SOG PCR.

All second PCR reactions were visualized by gel electrophoresis and sequenced if amplification was successful. Reactions were individually cleaned using 1.0x sample reaction volume of 2% Sera-Mag beads. For each sample analyzed, cleaned amplicons of the two PCRs (SOG and HD) were pooled in a 3:1 mass ratio on a per sample basis. Pooled samples were sequenced using ONT’s Rapid barcoding kit (SQK-RBK114.96) or Native barcoding kit (SQK-NBD114.96) following Luo et al. (18).

### 2.5 Improved and adapted bioinformatic strain-level diagnostic pipeline

Sequence data were then used as input for the strain-level diagnostic pipeline as provided via github https://github.com/ZhenyanLuo/MR_DP_tool. In brief, the basecalled reads were first filtered by NanoFilt v2.8.0 (25) with -q 15 -l 600 (Q15 for minimum quality and 600 bp for minimum read length) to drop low-quality reads, then reads were oriented using vsearch v.2.32.0 orient (26) and classified for different markers with blastn using reference databases from Luo et al. (18, 27). Reads for each marker were then clustered with vsearch v2.32.0 --cluster_size function (26). The clustered read consensus sequences were pairwise compared to every sequence in the reference database, then labelled with the most similar reference sequence ID, followed by grouping reference ID and similarity. Singleton clusters were pairwise compared to the reference sequences separately. All clusters were then grouped by similarity to reference sequences into four categories: highly identical (above 99%), partially highly identical (98∼99%), partially identical (95∼98%), and unclassified (below 95%). Categories with fewer than 10 reads were then removed for marker reporting. The interactive interface was built by Flet v1.0 (28).

To verify whether the bioinformatic tool can detect exotic strains, sample from the exotic strain *APG1* was used for testing. To detect exotic strains from airborne samples, sequenced samples with more than 2k copies of *A. psidii* were imported into the pipeline to generate diagnostic results. Samples with more than four markers at sufficient read counts were regarded as having sufficient evidence for strain-level diagnosis whereas samples less than four markers still returned individual marker results.

## 3 Results

### 3.1 Establishment of robust quantitative detection of target fungal groups

As Xylariales fungi are expected to be present in the Botanic Gardens’ environment, their consistent detection provides evidence that airborne biological material was successfully captured throughout the surveillance period. The Xylariales assay amplified all seven species tested within the Xylariales order and no other non-target species (Table S1). The linear regression of Cycle threshold (Ct) values against log₁₀-transformed copy number of a 10-fold dilution series of the synthetic oligonucleotide standard showed strong linearity (slope = −3.4108, y-intercept = 35.6676, R^2^= 0.9991), corresponding to a PCR amplification efficiency of 96.4%, confirming high PCR efficiency.

The *A. psidii* qPCR assay was designed within a multi-copy region of the *A. psidii* genome to maximize analytical sensitivity. The assay demonstrated high specificity, with amplification observed exclusively from *A. psidii* DNA and no cross-reactivity detected among nine non-target species tested (Table S2). Sensitivity testing showed robust amplification of target DNA, producing a Ct value of 19.2 from 800 pg of genomic DNA per PCR. Linear regression of Ct values against log₁₀-transformed copy number of a 10-fold dilution series of the synthetic oligonucleotide standard showed strong linearity (slope=−3.401, y-intercept=35.1257, R^2^=0.9993), corresponding to a PCR amplification efficiency of 96.8%, demonstrating excellent assay linearity and amplification performance across the tested dynamic range. No amplification was detected in any no-template control for all assays tested, indicating the absence of detectable contamination or non-specific amplification.

### 3.2 Automated samplers capture eDNA from nine botanical gardens across Australia

The DXE-1700 air sampling system was used for the automated collection of airborne eDNA samples. Air samplers were deployed across nine Botanical Gardens, including Darwin Botanic Garden, Cairns Botanic Garden, Lismore Botanic Garden, Sydney Botanic Garden, Australian National Botanic Garden (Canberra), Adelaide Botanic Garden, Melbourne Botanic Garden, Hobart Botanic Garden and Perth Botanic Garden, with data collected between 9 May 2025 and 27 March 2026 (Fig. 1).

During this period, 2,380 samples were collected and analysed by qPCR, of which 352 returned *A. psidii* detections (Fig. 2). *Austropuccinia psidii* was detected at five out of the nine Botanic Gardens, including Darwin, Cairns, Lismore, Sydney and Canberra. Lismore showed the highest concentration of *A. psidii* load and days of detection by a wide margin, followed by Sydney and Cairns, while Darwin and Canberra showed much lower levels and only limited days of detection (Table 3). The four remaining Botanic Gardens showed no detection of *A. psidii* DNA in 1134 air samples collected throughout the monitoring period at those sites. The timeline graphs of spore release events show a seasonal pattern in airborne inoculum, with peak detections occurring earlier (July) in northern Australia and progressively later (October) at more southern locations where myrtle rust is established (Lismore and Sydney), indicating a latitudinal shift in seasonal pathogen activity. The second target Xylariales is reported as airborne indicator fungus in Fig. 2 to verify collection and detection of airborne biota by the surveillance system, since airborne *A. psidii* spores were not expected to be present at all monitoring sites at all times.

**Fig 2.**
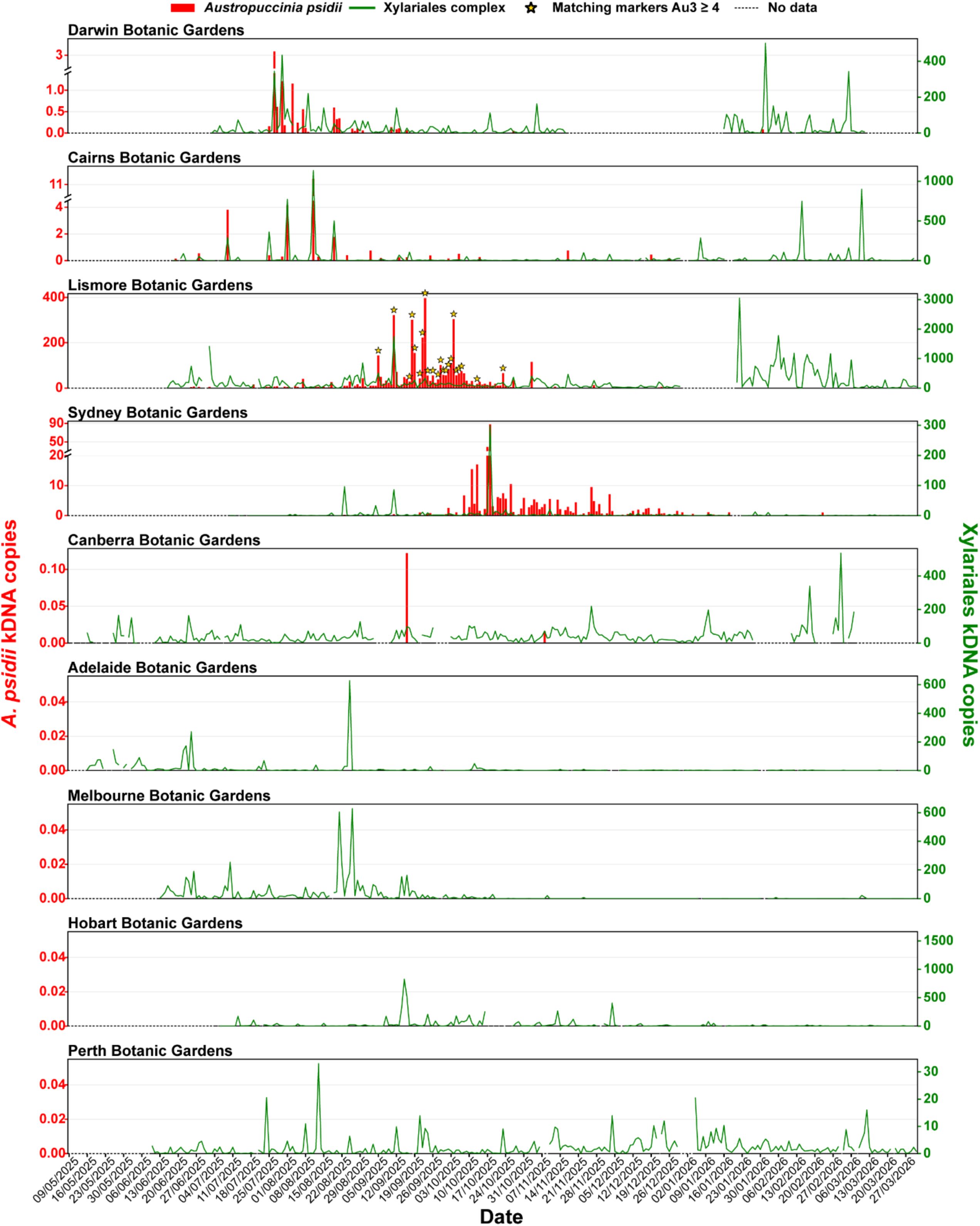
*Austropuccinia psidii* and Xylariales DNA detected across nine Botanic Gardens in Australia. Red bars show the amount of *A. psidii* DNA in kilocopies (kcopies) measured by qPCR whereas green lines indicate Xylariales as airborne indicator fungi for successful sample collection. Samples diagnosed as the pandemic reference strain (*Au3*) are marked with a yellow star above the bar. Date without data replaced with dashed line on x axis.

**Table 3.** Summary table of positive detection of *Austropuccinia psidii* and Xylariales complex across nine Botanic Gardens.

|  | **Collected Sample** | **Number of Non-Zero Samples for the Xylariales Complex** | **Number of Non-Zero Samples for *Austropuccinia psidii*** | **Number of Samples with >=2 kDNA copies of *Austropuccinia psidii*** |
|---|---|---|---|---|
| Darwin Botanic Gardens | 189 | 189 | 24 | 1 |
| Cairns Botanic Gardens | 277 | 276 | 24 | 3 |
| Lismore Botanic Gardens | 264 | 264 | 176 | 96 |
| Sydney Botanic Gardens | 261 | 225 | 124 | 36 |
| Canberra Botanic Gardens | 255 | 253 | 2 | 0 |
| Adelaide Botanic Gardens | 309 | 303 | 0 | 0 |
| Melbourne Botanic Gardens | 287 | 249 | 0 | 0 |
| Hobart Botanic Gardens | 258 | 254 | 0 | 0 |
| Perth Botanic Gardens | 280 | 270 | 0 | 0 |

**Table 3.** Summary of diagnostic results for analysed samples. Samples with fewer than four markers amplified were regarded as lacking sufficient evidence, whereas those with at least four markers amplified were considered to generate confirmatory conclusions. Diagnostic details for individual samples and markers are available in the supporting file.

| Total PCR Sample Count | Total sequenced Sample Count | Samples lacking sufficient evidence | Samples have sufficient evidence | Samples have all makers amplified | Numbers of Au3 samples |
|---|---|---|---|---|---|
| 136 | 88 | 66 | 22 | 5 | 22 |

### 3.3 *Austropuccinia psidii* strain level diagnostic PCR optimisation and ONT sequencing

We needed to streamline the diagnostic workflow designed by Luo et al. (18), to enable its application to large sample numbers and to improve its sensitivity to low *A. psidii* input DNA samples. Frist, we combined the amplification of the six SOG markers into a single 6-plex nested PCR. Additionally, one amplicon spanning regions of both *bW-HD1* and *bE-HD2* was chosen to capture the *HD* mating type marker. This allowed two PCR assays to capture all lineage discriminating markers within a *A. psidii* containing sample (Fig. 3A).

**Fig 3.**
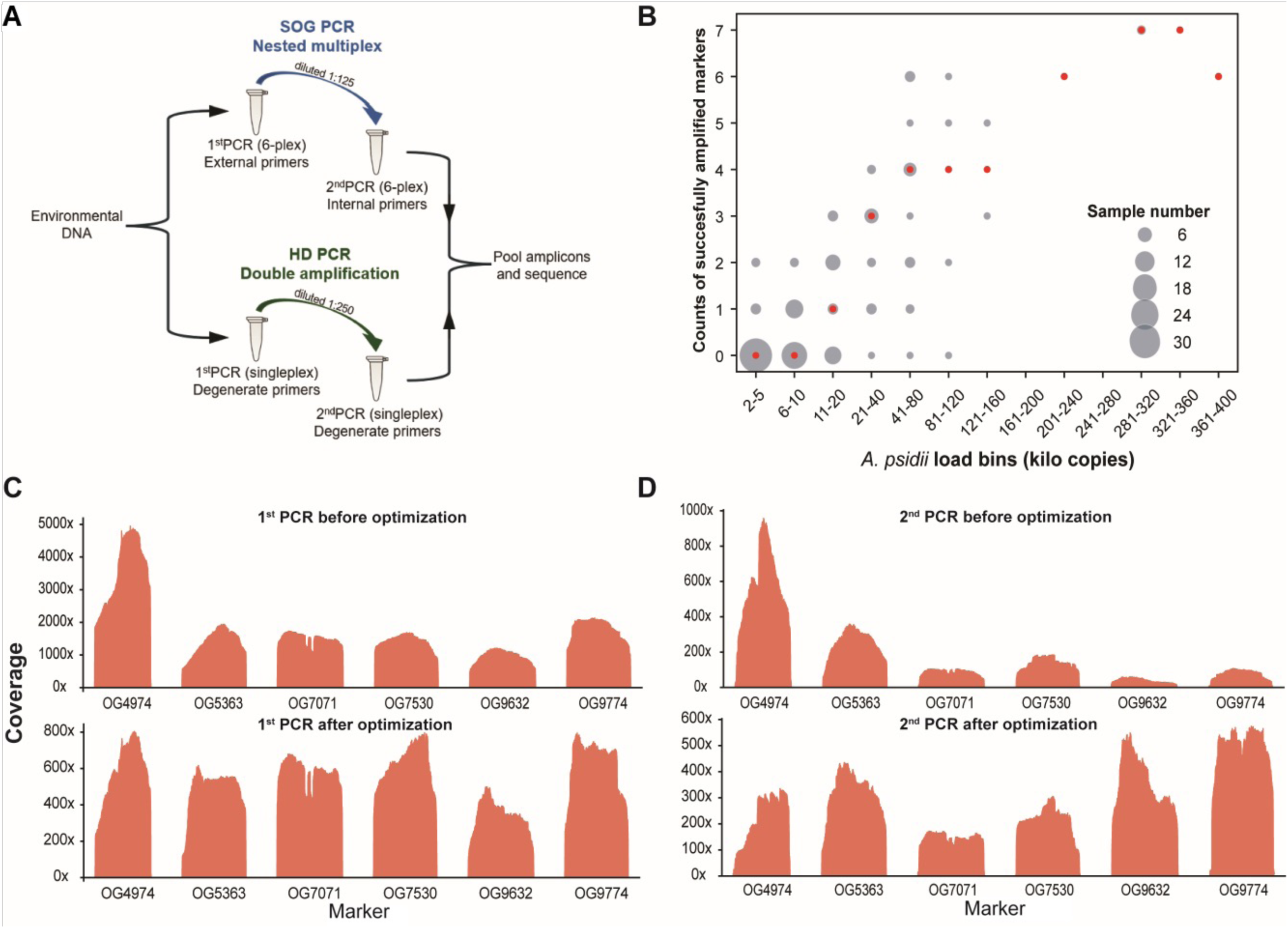
Successful optimization of the *A. psidii* strain level molecular diagnostics. **(A)** Amplicon sequencing workflow, where each sample undergoes two PCR assays to amplify 7 diagnostic markers. Two rounds of PCRs are necessary for eDNA samples. **(B)** Correlation between *A. psidii* load bins (kilocopies) and the number of amplified markers sufficient for strain-level diagnosis. Red dots represent median values, dot size represents the number of samples. **(C)** Number of reads matched to the six single-copy ortholog (SOG)–based markers (OG4974, OG5363, OG7071, OG7530, OG9632 and OG9774), before (500 nM equimolar, top) and after (bottom) primer concentration optimization. **(D)** Number of reads matched to the six SOG markers, before (500 nM equimolar, top) and after (bottom)primer concentration optimization.

We first established a baseline multiplex SOG PCR assay, where equimolar primer concentrations (500 nM) of the original SOG primers designed by Luo et al. (18) were used to amplify DNA extracted from spores of the pandemic reference strain Au3 (29). These multiplex reactions were sequenced using ONT Rapid Barcoding for quick turnaround and analyzed in real-time using RAMPART (30), where each SOG amplicon within the multiplex reaction was quantified as a proxy for amplification efficiency. By iteratively adjusting initial primer concentrations to balance over or underrepresented amplicons, we substantially reduced amplification bias between the SOGs within the multiplex reaction (Fig. 3C).

Although effective with gDNA extract as templates, the *HD* and multiplex SOG assays could not reliably amplify from the low-yield eDNA samples extracted from the spore traps, necessitating a second round of PCR for both assays, using diluted first round amplicons as template. This second reaction restored detectable bands on agarose gels, but introduced significant off-target amplification within the multiplex reaction, producing multiple bands of varying lengths that confounded detection of diagnostic amplicons (SFig. 1A).

By designing a set of nested primers for each SOG and screening to minimize cross-primer interactions, we developed the nested SOG PCR, maintaining the six-plex conditions and largely eliminated off-target amplification (SFig. 1B). The conditions for this nested PCR reaction were optimized using the same iterative approach as before, using amplicons generated from the optimized first PCR/external primer multiplex reaction as template. To minimize amplification bias, the second PCRs were run for only 15 cycles, producing a suitable compromise for signal against noise (Fig. 3D).

Due to variation within the *HD* region between *A. psidii* strains, the *HD* PCR relies on degenerate primers requiring reaction conditions incompatible with multiplexing with the SOGs. Once both SOG and *HD* assays were optimized, each eDNA sample identified to contain >2k copies *A. psidii* by qPCR was processed using each assay separately and amplicons pooled per sample before sequencing with ONT Native Barcoding.

### 3.4 Testing and application of the strain-level diagnostic tool

To improve the usability, reproducibility, and efficiency of the *A. psidii* strain level diagnostic tool, we refined the bioinformatics pipeline published in 2025 (18) (Fig. 4). To test whether the strain-level diagnostic pipeline can distinguish exotic biotypes, DNA extracted from pure spores of the exotic strain APG1 and the pandemic reference strain Au3 were amplified with diagnostic primers and sequenced. After quality filtering with Q15 and a minimum length of 600 bp, only half of the reads, which were high quality, remained for further classification with blast (27) and orientating with vsearch v.2.32.0 (26) (Fig. 4). Over 95% of these reads were processed for classification (Fig. 4A & 4B). For the APG1 strain, all seven markers returned two alleles detected, both matching to APG1 reference data with higher than 99% similarity (Fig. 4B & 4C). The expected result was also returned for the Au3 sample, indicating the diagnostic tool works effectively. Furthermore, the pipeline was applied to five additional exotic *A. psidii* strains, all strains were correctly identified as exotic, further supporting the reliability of the diagnostic tool across a broader range of strains (Table S3).

**Fig 4.**
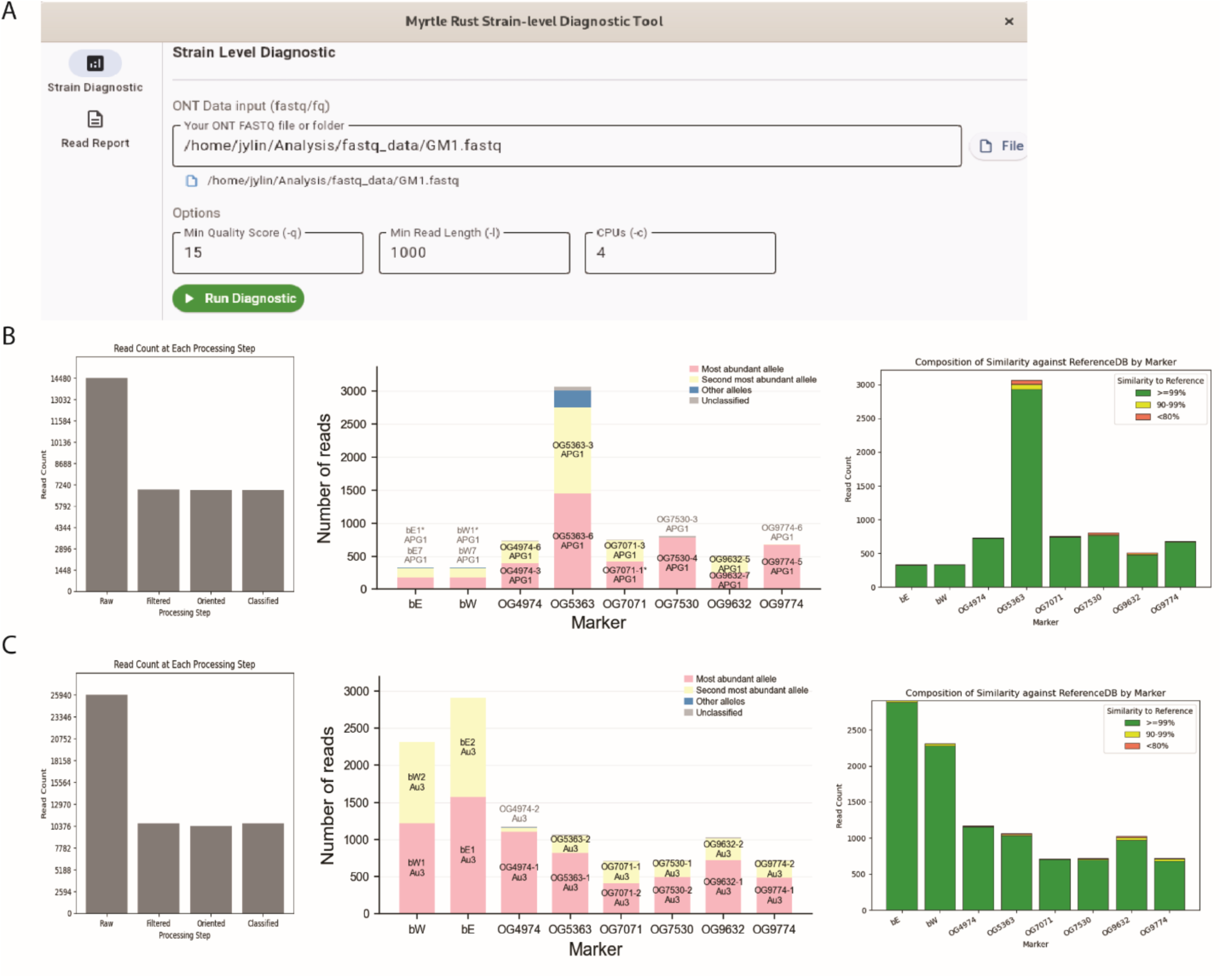
Optimized Graphical User Interface of the *A. psidii* strain level bioinformatic diagnostic tool. **(A)** Interactive interface of the strain-level diagnostic tool, can specify FASTQ input, run options, and output the run log details. **(B)** Diagnostic report for an APG1 strain spore sample, markers were identified match to APG1 rather than Au3. **(C)** Diagnostic report for an Au3 strain spore sample, markers were identified match to Au3.

In total, we received 2380 samples and 136 samples that were above the 2k copies APLoad cut-off, 88 samples were sequenced, 76 samples had at least one marker amplified, and 22 samples had at least four markers amplified for confirmatory diagnosis (Table 3 & Fig. 3C). Overall, all amplified, sequenced, and analysed samples suggest the presence of only the pandemic strain of *A. psidii* to be present in Australia. We did not detect any exotic strains in any of the samples from across four Australian Botanical Gardens which have positive *A. psidii* qPCR results.

## 4 Discussion

### 4.1 Summary of Results

This study demonstrates the feasibility of a coordinated national surveillance network for airborne *A. psidii* spores that integrates environmental sampling, molecular diagnostics, and biosecurity monitoring across Australia’s Botanic Garden network. Australia currently hosts only the pandemic strain of *A. psidii*, while additional exotic strains remain established overseas and represent significant biosecurity threats due to their potential impacts on native Myrtaceae and the difficulty of distinguishing them morphologically from the pandemic strain. The collaborative framework established through partnerships between government, research organisations, Botanic Gardens, and industry provides a scalable platform for early detection and rapid assessment of incursions that may otherwise remain undetected without molecular tools.

### 4.2 qPCR as pre-screening and the minimum DNA load required for strain-level diagnosis

In our workflow, qPCR served two roles. Firstly, the co-amplification of Xylariales, which can serve as airborne indicator fungi to confirm that each sampler was functioning, it allowed true negatives to be distinguished from sampler failure, reducing the false negatives at the detection stage. Secondly, qPCR acted as a pre-screening step for ensuring that only samples with sufficient *A. psidii* DNA were taken forwards for sequencing reduce cost and turnaround time across a large surveillance network. The number of diagnostic markers successfully sequenced increased with *A. psidii* load measured by qPCR, while samples below 2k copies often only recovered small subset of the marker set. On this basis, at least 2k copies of the targeted gene region of *A. psidii* are recommended before attempting strain-level diagnosis, with 41k copies recovered a median of four of the seven diagnostic markers. Improving amplicon yield from low-copy samples will be necessary for future work, as it would improve the chance of detecting *A. psidii* early in an incursion and reduce false negatives. The conversion of LSU copies per spore was not undertaken in this study but could be addressed in future work. Fungal nuclear rRNA operons can occur in tens to hundreds of copies per genome, and determination of the LSU copy number in *A. psidii* would allow estimation of the number of target molecules per spore and provide a more accurate assessment of the analytical sensitivity of this strain-level diagnostic (31).

### 4.3 ONT sequencing of eDNA as a tool for strain-level biosecurity surveillance

Long-read ONT sequencing enables the full-length amplification and phasing of diagnostic loci, as each read spans multiple variant sites across a single marker locus. These are particularly benefits for strain-level diagnosis of *A. psidii*, for which only a limited number of reference genomes are available for designing diagnostic markers. Long reads may also help detect new allele combinations arising from genetic exchange, as *A. psidii* is potentially able to complete sexual reproduction on a single host (32, 33). Although individual ONT reads carry higher error rates than short-read platforms, building consensus sequences can significantly reduce the random sequencing error and provide sufficient evidence for diagnosis. However, consensus building requires adequate read depth at each marker, which in turn depends on sufficient amplicon yield (34).

The strain-level diagnostic component of the study highlighted both the value and the current limitations of eDNA-based surveillance. Of the samples collected, only a subset contained sufficient target DNA for sequencing and strain determination, ultimately confirming the presence of the pandemic strain in samples from Lismore Rainforest Botanic Gardens. While no exotic strains were detected, the recovery of additional haplotype sequences suggests ongoing genetic variation within Australian populations of *A. psidii* and warrants continued investigation. The findings also indicate that adapting sampling strategies, such as increasing DNA accumulation through longer collection intervals, may improve the recovery of material suitable for strain-level diagnostics and enhance the sensitivity of future surveillance programs.

### 4.4 Detection of *A. psidii* spores from Canberra and future work

Our detection of myrtle rust in the Australian National Botanic Garden supports the ACT government report of the disease in Canberra (15) and confirm its continued presence or iterative re-introduction.

The established network of automated air samplers in this study is well suited for continuous, long-term monitoring and could be integrated into national biosecurity surveillance programs. In the future, linking airborne *A. psidii* detections with meteorological data, such as wind direction, humidity and temperature, could support the prediction of the spread of *A. psidii* from coast to inland across Australia.

Beyond pathogen detection, the surveillance system generated actionable information for conservation and biosecurity decision-making. The network enabled airborne detections to be linked with on-ground scouting and disease management activities, supporting protection of threatened plant species and vulnerable ecosystems. More broadly, the project strengthened community awareness and engagement, while demonstrating how integrated surveillance networks can contribute to long-term preparedness for emerging plant health threats and support Australia’s environmental biosecurity objectives and protecting it’s threatened species.

## Supporting information

STable1

STable2

STable3

STable4

SFig1

Supplemental methods and results

## Data availability

The ONT sequencing data generated and the bioinformatic pipeline used in this study are public available in Figshare at https://doi.org/10.6084/m9.figshare.35336254. All other data supporting this study are provided in the supplementary files.

## Author Contributions

Field work by JS, RK, NT, PC and AB

Lab work by NH, KH, DGD, JS, RK, TB and LM

Bioinformatic work by ZL

Bioinformatic pipeline tested by PT

Data visualized by KH, RK, JS, PC, AB and ZL

Website development by YL

All authors involved in writing manuscript.

## Acknowledgments

We wish to acknowledge the ongoing work of Australian plant pathologists and collection curators for their help in providing specimens, in particular Karren Cowan and Dr Jordan Bailey (NSW DPI), Dr Louise Shuey and Dr Yu Pei Tan (Qld DAF), Mark Butt and Dr Tara Garrard (SARDI) and Mary Catherine Aime (Purdue University, USA) with appreciated advice from Dr Alistair McTaggart (UQ) and Dr Regina Billones Baaijens. We acknowledge with thanks contribution from Zoe Knapp (formerly of ANBG) for support coordinating Botanic Garden partners during the project application phase (Table 4). Parts of this work (assay development) was supported by the Australian Government as part of its Rural R&D for Profit Program. This article presents project activities that was supported by the Australian Government Saving Native Species Program within the Department of Climate Change, Energy, the Environment, and Water (DEECCW). This work was supported by computational resources provided by the Australian Government through the National Computational Infrastructure (NCI) under the ANU Merit Allocation Scheme.

**Table 4.** Participating Botanic Gardens, site collaborators, and sample numbers collected during the study.

| **Botanic Garden** | **State/Territory** | **Site collaborator(s)** | **Samples collected (n)** |
|---|---|---|---|
| Adelaide Botanic Garden | South Australia | Mark Osborn; Andrew Hart | 309 |
| Royal Botanic Garden Sydney | New South Wales | John Larsen; Damian Wrigley | 261 |
| Royal Tasmanian Botanical Gardens | Tasmania | David Reid; Laura Williams | 258 |
| Australian National Botanic Gardens | Australian Capital Territory | Craig Cosgrove; Geoff West | 255 |
| Kings Park and Botanic Garden | Western Australia | Amanda Shade | 280 |
| Royal Botanic Gardens Victoria (Melbourne Gardens) | Victoria | Dermot Molloy; Clare Hart | 287 |
| George Brown Darwin Botanic Gardens | Northern Territory | Ben Lui | 189 |
| Lismore Rainforest Botanic Gardens | New South Wales | Peter Gould | 264 |
| Cairns Botanic Gardens | Queensland | Charles Clarke; Cadel Boyce | 277 |
| Mount Lofty Botanic Garden | South Australia | Not recorded in collaborator list | 126 |
| Total |  |  | 2506 |

