## Supplementary material for "Strain level diagnostics of a key forest pathogen from complex environmental DNA samples at scale": STable1

| Order | Species Name | Sample ID |
| --- | --- | --- |
| **Cladosporiales** | *Cladosporium cladosporioides* | DAR 70301 |
| **Glomerellales** | *Colletotrichum acutatum* | DAR 76888 |
| **Glomerellales** | *Colletotrichum gloeosporioides* | DAR 77295 |
| **Xylariales** | *Cryptovalsa rabenhorstii* | DAR 81041 |
| **Xylariales** | *Diatrypella vulgaris* | DAR 81031 |
| **Xylariales** | *Eutypa lata* | DAR 79098 |
| **Xylariales** | *Eutypa lata* | DAR 77738 |
| **Xylariales** | *Eutypa lata* | DAR 77740 |
| **Xylariales** | *Eutypa lata* | DAR 79128 |
| **Xylariales** | *Eutypella australiensis* | DAR 80712 |
| **Xylariales** | *Eutypella citricola* | DAR 81036 |
| **Xylariales** | *Eutypella cryptovalsoidea* | DAR 81038 |
| **Xylariales** | *Eutypella microtheca* | DAR 81040 |
| **Botryosphaeriales** | *Dothiorella viticola* | DAR 80992 |
| **Botryosphaeriales** | *Lasiodiplodia theobromae* | DAR 82122 |
| **Botryosphaeriales** | *Lasiodiplodia theobromae* | DAR 81024 |
| **Botryosphaeriales** | *Lasiodiplodia gonubiensis* | BRIP 54897 c |
| **Botryosphaeriales** | *Spencermartinsia viticola* | DAR 80531 |
| **Botryosphaeriales** | *Neoscytalidiatum dimidiatum* | BRIP 46434 a |
| **Botryosphaeriales** | *Spencermartinsia viticola* | DAR 78872 |
| **Sordariales** | *Chaetomium sp.* | BRIP 47322 e |
| **Pleosporales** | *Phomopsis viticola* | DAR 69474 |
| **Pleosporales** | *Phomopsis viticola* | DAR 69489 |

| **Source** | **ED qPCR Result (Ct value)** |
| --- | --- |
| Karren Cowan, DPI, NSW | ND |
| Karren Cowan, DPI, NSW | ND |
| Karren Cowan, DPI, NSW | ND |
| Karren Cowan, DPI, NSW | 17.9 |
| Karren Cowan, DPI, NSW | 18.5 |
| Karren Cowan, DPI, NSW | 19.8 |
| Karren Cowan, DPI, NSW | 19.3 |
| Karren Cowan, DPI, NSW | 19.7 |
| Karren Cowan, DPI, NSW | 18.9 |
| Karren Cowan, DPI, NSW | 17.9 |
| Karren Cowan, DPI, NSW | 18.9 |
| Karren Cowan, DPI, NSW | 18.1 |
| Karren Cowan, DPI, NSW | 19.2 |
| Karren Cowan, DPI, NSW | ND |
| Karren Cowan, DPI, NSW | ND |
| Karren Cowan, DPI, NSW | ND |
| Yu Pei, DAF Qld | ND |
| Karren Cowan, DPI, NSW | ND |
| Yu Pei, DAF Qld | ND |
| Karren Cowan, DPI, NSW | ND |
| Yu Pei, DAF Qld | ND |
| Karren Cowan, DPI, NSW | ND |
| Karren Cowan, DPI, NSW | ND |
