## Supplementary material for "Strain level diagnostics of a key forest pathogen from complex environmental DNA samples at scale": STable2

| Common Name | Species Name | Sample ID | Source |
| --- | --- | --- | --- |
| **Leaf Rust** | *Puccinia triticina* | PtAus0001 | Mark Butt, SARDI, SA |
| **Leaf Rust** | *Puccinia triticina* | PtAus0002 | Mark Butt, SARDI, SA |
| **Stripe Rust** | *Puccinia striiformis* | PsAus0001 | Mark Butt, SARDI, SA |
| **Stem Rust** | *Puccinia graminis* | PgAus0001 | Mark Butt, SARDI, SA |
| **Stem Rust** | *Puccinia graminis* | PgAus0002 | Mark Butt, SARDI, SA |
| **Stem Rust** | *Puccinia graminis* | PgAus0003 | Mark Butt, SARDI, SA |
| **Stem Rust** | *Puccinia graminis* | PgAus0004 | Mark Butt, SARDI, SA |
| **Monstera rust** | *Puccinia paullula* | PpAus0001 | Louise Shuey, DPI, QLD |
| **Unknown** | *Puccinia sp.* | PspAus001 | Tara Gerrard, SARDI, SA |
| **Lemongrass Rust** | *Puccinia nakanishikii* | PUR:NT18b | Mary Catherine Aime, Purdue University, USA |
| **Lemongrass Rust** | *Puccinia nakanishikii* | N16490 | Mary Catherine Aime, Purdue University, USA |
| **NA** | *Masseeella capparis* | 57656 a | Yu Pei Tan, DPI, Qld |
| **NA** | *Puccinia saccardoi* | 68534 a | Yu Pei Tan, DPI, Qld |
| **NA** | *Sphaerophragmium acaciae* | 67961 a | Yu Pei Tan, DPI, Qld |
| **Myrtle rust** | *Austropuccinia psidii* | ApsAus0001 | Louise Shuey, DPI, QLD |

| **Aps qPCR Result (Ct value)** |
| --- |
| ND |
| ND |
| ND |
| ND |
| ND |
| ND |
| ND |
| ND |
| ND |
| ND |
| ND |
| ND |
| ND |
| ND |
| **19.2** |
