## Supplementary material for "Strain level diagnostics of a key forest pathogen from complex environmental DNA samples at scale": STable3

| **Sample** | **Source** | **bE** | **bW** |
| --- | --- | --- | --- |
| **AU3** | Spores | bE1_Au3(ref) (31.8%),<br>bE2_Au3(ref) (68.1%) | bW1_Au3(ref) (32.2%),<br>bW2_Au3(ref) (67.4%) |
| **APG1** | Spores (Single pustule) | bE1*_APG1(ref) (43.3%),<br>bE7_APG1(ref) (54.0%) | bW1*_APG1(ref) (43.3%),<br>bW7_APG1(ref) (54.0%) |
| **JM1** | Spores | bE5_MF1(ref) (41.3%),<br>bE6_MF1(ref) (58.6%) | bW5_MF1(ref) (41.7%),<br>bW6_MF1(ref) (58.1%) |
| **JM13** | Spores | bE1*_APG1(ref) (2.4%),<br>bE5_MF1(ref) (29.9%),<br>bE6_MF1(ref) (45.7%),<br>bE7_APG1(ref) (4.2%) | bW1*_APG1(ref) (2.2%),<br>bW5_MF1(ref) (30.0%),<br>bW6_MF1(ref) (46.1%),<br>bW7_APG1(ref) (4.3%) |
| **JRM1** | Spores | bE1*_APG1(ref) (6.9%),<br>bE5_MF1(ref) (31.3%),<br>bE6_MF1(ref) (47.5%),<br>bE7_APG1(ref) (11.7%),<br>bE8_CA (0.8%),<br>bE9_CA (0.3%) | bW1*_APG1(ref) (6.9%),<br>bW5_MF1(ref) (31.7%),<br>bW6_MF1(ref) (47.8%),<br>bW7_APG1(ref) (11.7%),<br>bW8_CA (0.8%),<br>bW9_CA (0.3%) |
| **MF1B** | Spores (Single pustule) | bE5_MF1(ref) (41.6%),<br>bE6_MF1(ref) (57.9%) | bW5_MF1(ref) (41.2%),<br>bW6_MF1(ref) (58.3%) |
| **PROG** | Spores | bE5_MF1(ref) (75.2%),<br>bE6_MF1(ref) (24.1%) | bW5_MF1(ref) (75.1%),<br>bW6_MF1(ref) (24.3%) |

| **OG4974** | **OG5363** | **OG7071** |
| --- | --- | --- |
| OG4974-1_Au3(ref) (47.5%),<br>OG4974-2_Au3(ref) (48.6%) | OG5363-1_Au3(ref) (98.7%) | OG7071-1_Au3(ref) (36.1%),<br>OG7071-2_Au3(ref) (58.2%) |
| OG4974-3_APG1(ref) (53.5%),<br>OG4974-6_APG1(ref) (45.3%) | OG5363-3_APG1(ref) (42.7%),<br>OG5363-5_MF1(ref) (8.3%),<br>OG5363-6_APG1(ref) (47.0%) | OG7071-1*_APG1(ref) (55.1%),<br>OG7071-3_APG1(ref) (43.7%) |
| OG4974-4_MF1(ref) (42.5%),<br>OG4974-5_MF1(ref) (56.1%) | OG5363-4_MF1(ref) (27.2%),<br>OG5363-5_MF1(ref) (71.8%) | OG7071-4_MF1(ref) (65.3%),<br>OG7071-5_MF1(ref) (32.6%) |
| OG4974-3_APG1(ref) (20.8%),<br>OG4974-4_MF1(ref) (11.0%),<br>OG4974-5_MF1(ref) (25.3%),<br>OG4974-6_APG1(ref) (39.0%) | OG5363-3_APG1(ref) (15.9%),<br>OG5363-5_MF1(ref) (55.9%),<br>OG5363-6_APG1(ref) (25.5%) | OG7071-1*_APG1(ref) (62.0%),<br>OG7071-3_APG1(ref) (28.9%),<br>OG7071-5_MF1(ref) (7.7%) |
| OG4974-3_APG1(ref) (18.6%),<br>OG4974-4_MF1(ref) (27.2%),<br>OG4974-5_MF1(ref) (12.6%),<br>OG4974-6_APG1(ref) (40.6%) | OG5363-3_APG1(ref) (34.6%),<br>OG5363-4_MF1(ref) (0.4%),<br>OG5363-5_MF1(ref) (26.5%),<br>OG5363-6_APG1(ref) (35.4%) | OG7071-1*_APG1(ref) (60.1%),<br>OG7071-3_APG1(ref) (34.9%),<br>OG7071-5_MF1(ref) (3.3%) |
| OG4974-4_MF1(ref) (40.3%),<br>OG4974-5_MF1(ref) (58.2%) | OG5363-4_MF1(ref) (1.6%),<br>OG5363-5_MF1(ref) (97.2%) | OG7071-4_MF1(ref) (70.7%),<br>OG7071-5_MF1(ref) (28.8%) |
| OG4974-4_MF1(ref) (48.4%),<br>OG4974-5_MF1(ref) (50.0%) | OG5363-4_MF1(ref) (63.5%),<br>OG5363-5_MF1(ref) (36.0%) | OG7071-4_MF1(ref) (76.0%),<br>OG7071-5_MF1(ref) (22.5%) |

| OG7530 | OG9632 | OG9774 |
| --- | --- | --- |
| OG7530-1_Au3(ref) (36.7%), OG7530-2_Au3(ref) (59.1%) | OG9632-1_Au3(ref) (13.6%), OG9632-2_Au3(ref) (72.7%) | OG9774-1_Au3(ref) (68.0%), OG9774-2_Au3(ref) (27.0%) |
| OG7530-4_APG1(ref) (96.8%) | OG9632-5_APG1(ref) (46.9%), OG9632-7_APG1(ref) (49.6%) | OG9774-5_APG1(ref) (98.0%), OG9774-6_APG1(ref) (1.3%) |
| OG7530-5*_LFNJM1(ref) (1.0%), OG7530-5_MF1(ref) (29.0%), OG7530-6_MF1(ref) (68.4%) | OG9632-3_MF1(ref) (40.2%), OG9632-4_MF1(ref) (41.0%) | OG9774-3_LFNJM1(ref) (63.3%), OG9774-4_MF1(ref) (31.3%), OG9774-6_APG1(ref) (1.3%) |
| OG7530-3_APG1(ref) (0.4%), OG7530-4_APG1(ref) (49.4%), OG7530-5_MF1(ref) (9.6%), OG7530-6_MF1(ref) (11.1%) | OG9632-3_MF1(ref) (19.7%), OG9632-4_MF1(ref) (14.5%), OG9632-5_APG1(ref) (19.3%), OG9632-7_APG1(ref) (29.3%) | OG9774-3_LFNJM1(ref) (1.9%), OG9774-4_MF1(ref) (7.6%), OG9774-5_APG1(ref) (26.9%), OG9774-6_APG1(ref) (61.5%) |
| OG7530-4_APG1(ref) (64.0%), OG7530-5_MF1(ref) (8.8%), OG7530-6_MF1(ref) (22.5%) | OG9632-3_MF1(ref) (12.7%), OG9632-4_MF1(ref) (16.3%), OG9632-5_APG1(ref) (34.2%), OG9632-7_APG1(ref) (32.6%) | OG9774-3_LFNJM1(ref) (8.1%), OG9774-5_APG1(ref) (33.1%), OG9774-6_APG1(ref) (55.2%) |
| OG7530-5_MF1(ref) (38.7%), OG7530-6_MF1(ref) (58.1%) | OG9632-3_MF1(ref) (69.7%), OG9632-4_MF1(ref) (27.0%) | OG9774-3_LFNJM1(ref) (39.2%), OG9774-4_MF1(ref) (58.3%) |
| OG7530-5_MF1(ref) (42.6%), OG7530-6_MF1(ref) (53.8%) | OG9632-3_MF1(ref) (62.3%), OG9632-4_MF1(ref) (26.4%) | OG9774-3_LFNJM1(ref) (45.2%), OG9774-4_MF1(ref) (48.1%), OG9774-6_APG1(ref) (2.3%) |

| **Result** |
| --- |
| match to the pandemic biotype |
| match to the APG1 biotype |
| match to the JM1/MF1 biotype |
| match to the MF1/APG1 biotype |
| match to the MF1/APG1 biotype |
| match to the MF1 biotype |
| match to the MF1 biotype |
