## Supplementary material for "Strain level diagnostics of a key forest pathogen from complex environmental DNA samples at scale": STable4

| Sample name | bE | bW | OG4974 | OG5363 | OG7071 | OG7530 | OG9632 | OG9774 |
|---|---|---|---|---|---|---|---|---|
| 467 | NA | NA | OG4974-2_Au3 (87.87%) | NA | NA | NA | NA | NA |
| 131 | NA | NA | NA | OG5363-2_Au3 (91.30%) | NA | NA | NA | NA |
| 208 | NA | NA | NA | NA | NA | OG7530-2_Au3 (88.50%) | NA | NA |
| 660 | NA | NA | NA | NA | NA | NA | NA | OG9774-1_Au3 (89.43%) |
| 478 | NA | NA | NA | OG5363-2_Au3 (95.00%) | NA | NA | OG9632-2_Au3 (81.96%) | NA |
| 790 | NA | NA | NA | NA | NA | NA | OG9632-2_Au3 (84.60%) | NA |
| 435 | NA | NA | NA | NA | NA | OG7530-2_Au3 (91.73%) | NA | NA |
| 868 | NA | NA | OG4974-2_Au3 (85.64%) | OG5363-1_Au3 (83.49%) | NA | NA | NA | NA |
| 801 | NA | NA | OG4974-2_Au3 (75.00%) | NA | NA | NA | NA | OG9774-1_Au3 (75.33%) |
| 782 | NA | NA | NA | NA | NA | NA | OG9632-1_Au3 (82.95%) | NA |
| 659 | NA | NA | NA | NA | NA | OG7530-1_Au3 (86.67%) | NA | NA |
| 670 | NA | NA | NA | NA | OG7071-2_Au3 (66.67%) | NA | OG9632-2_Au3 (78.91%) | OG9774-1_Au3 (78.05%) |
| 931 | bE1_Au3 (100.00%) | bW1_Au3 (100.00%) | OG4974-2_Au3 (92.59%) | NA | NA | OG7530-1_Au3 (2.86%); OG7530-2_Au3 (97.14%) | NA | OG9774-2_Au3 (76.35%) |
| 468 | NA | NA | NA | NA | NA | OG7530-2_Au3 (86.08%) | NA | OG9774-2_Au3 (50.35%); OG9774-3_LFNJM1 (2.84%) |
| 976 | bE2_Au3 (100.00%) | bW2_Au3 (100.00%) | NA | OG5363-1_Au3 (98.12%) | OG7071-1_Au3 (83.48%) | NA | NA | OG9774-1_Au3 (85.21%) |
| 860 | NA | NA | NA | OG5363-1_Au3 (90.18%) | NA | NA | OG9632-2_Au3 (82.79%) | NA |
| 954 | NA | NA | OG4974-1_Au3 (43.89%); OG4974-2_Au3 (41.73%) | OG5363-2_Au3 (33.33%) | NA | NA | NA | NA |
| 812 | NA | NA | NA | NA | NA | OG7530-2_Au3 (88.86%) | NA | NA |
| 933 | NA | NA | NA | NA | OG7071-2_Au3 (96.43%) | NA | OG9632-1_Au3 (88.56%) | OG9774-1_Au3 (53.85%) |
| 845 | bE1_Au3 (46.73%); bE2_Au3 (51.87%) | bW1_Au3 (46.73%); bW2_Au3 (52.34%) | OG4974-1_Au3 (30.60%); OG4974-2_Au3 (59.02%) | OG5363-2_Au3 (100.00%) | NA | NA | NA | OG9774-1_Au3 (45.29%); OG9774-2_Au3 (40.97%) |
| 965 | bE2_Au3 (99.72%) | bW2_Au3 (99.72%) | NA | NA | OG7071-1_Au3 (84.43%); OG7071-2_Au3 (2.46%) | OG7530-2_Au3 (97.37%) | OG9632-1_Au3 (26.39%); OG9632-2_Au3 (47.22%); OG9632-3_MF1 (2.78%) | OG9774-1_Au3 (58.93%); OG9774-2_Au3 (13.87%) |
| 953 | bE2_Au3 (99.31%) | bW2_Au3 (100.00%) | OG4974-1_Au3 (84.21%) | OG5363-2_Au3 (50.00%) | OG7071-1_Au3 (72.92%); OG7071-2_Au3 (12.50%) | OG7530-1_Au3 (37.74%); OG7530-2_Au3 (54.72%) | OG9632-1_Au3 (74.72%); OG9632-2_Au3 (14.13%) | OG9774-1_Au3 (46.47%); OG9774-2_Au3 (17.65%); OG9774-3_LFNJM1 (8.53%) |
| 1008 | bE1_Au3 (8.97%); bE2_Au3 (91.03%) | bW1_Au3 (8.97%); bW2_Au3 (91.03%) | OG4974-1_Au3 (45.33%); OG4974-2_Au3 (33.33%) | OG5363-1_Au3 (96.97%) | OG7071-2_Au3 (100.00%) | OG7530-1_Au3 (39.34%); OG7530-2_Au3 (45.08%) | OG9632-1_Au3 (41.00%); OG9632-2_Au3 (34.17%); OG9632-3_MF1 (5.30%) | OG9774-2_Au3 (91.82%) |
| 964 | bE1_Au3 (37.36%); bE2_Au3 (61.54%) | bW1_Au3 (37.36%); bW2_Au3 (62.64%) | OG4974-1_Au3 (29.85%); OG4974-2_Au3 (59.70%) | OG5363-1_Au3 (60.00%) | OG7071-1_Au3 (68.36%); OG7071-2_Au3 (15.25%) | OG7530-1_Au3 (72.48%); OG7530-2_Au3 (14.77%) | OG9632-2_Au3 (78.17%) | OG9774-2_Au3 (88.89%) |
| 942 | NA | NA | OG4974-1_Au3 (44.78%); OG4974-2_Au3 (29.85%) | OG5363-1_Au3 (85.29%) | OG7071-1_Au3 (84.21%) | OG7530-1_Au3 (39.47%); OG7530-2_Au3 (31.58%) | OG9632-1_Au3 (81.70%); OG9632-2_Au3 (11.41%) | OG9774-1_Au3 (20.44%); OG9774-2_Au3 (49.64%) |
| 489 | NA | NA | NA | NA | NA | NA | NA | NA |
| 932 | NA | NA | NA | NA | NA | NA | NA | NA |
| 547 | NA | NA | NA | NA | NA | NA | NA | OG9774-1_Au3 (66.67%) |
| 456 | NA | NA | NA | NA | NA | NA | NA | NA |
| 245 | NA | NA | NA | NA | NA | NA | NA | NA |

| | | | | | | | | |
|---|---|---|---|---|---|---|---|---|
| 429 | NA | bW2_Au3 (100.00%) | NA | NA | NA | NA | NA | NA |
| 174 | NA | NA | NA | NA | NA | NA | NA | NA |
| 823 | bE1_Au3 (99.67%) | bW1_Au3 (99.67%) | NA | NA | NA | NA | NA | NA |
| 368 | bE1_Au3 (100.00%) | bW1_Au3 (100.00%) | NA | NA | NA | NA | NA | OG9774-1_Au3 (60.00%) |
| 783 | NA | NA | NA | NA | NA | NA | NA | NA |
| 847 | NA | NA | NA | NA | NA | NA | NA | NA |
| 987 | NA | NA | NA | NA | NA | NA | NA | NA |
| 695 | NA | NA | NA | NA | NA | NA | NA | NA |
| 1010 | bE2_Au3 (100.00%) | bW2_Au3 (100.00%) | NA | NA | NA | NA | NA | NA |
| 430 | bE1_Au3 (38.67%); bE2_Au3 (34.78%) | bW1_Au3 (38.67%); bW2_Au3 (37.07%) | NA | NA | NA | NA | NA | OG9774-1_Au3 (60.00%) |
| 834 | NA | NA | NA | NA | NA | NA | NA | NA |
| 859 | NA | NA | NA | NA | NA | NA | NA | NA |
| 943 | | | | | | | | |
| 1282 | NA | NA | NA | NA | NA | NA | OG9632-2_Au3 (87.54%) | OG9774-1_Au3 (80.72%) |
| 1272 | NA | NA | OG4974-2_Au3 (82.35%) | NA | NA | NA | NA | NA |
| 1360 | NA | NA | OG4974-1_Au3 (50.00%) | NA | NA | NA | OG9632-1_Au3 (81.52%) | NA |
| 1561 | NA | NA | NA | NA | OG7071-1_Au3 (91.68%) | NA | NA | NA |
| 1399 | NA | NA | NA | NA | NA | NA | OG9632-2_Au3 (87.25%) | NA |
| 1452 | NA | NA | NA | NA | OG7071-1_Au3 (82.96%) | NA | NA | NA |
| 1337 | NA | NA | NA | NA | NA | OG7530-1_Au3 (90.32%) | NA | NA |
| 1442 | NA | NA | NA | NA | OG7071-1_Au3 (91.21%) | OG7530-1_Au3 (100.00%) | OG9632-2_Au3 (78.16%) | NA |
| 1413 | NA | NA | NA | OG5363-1_Au3 (78.26%) | NA | NA | NA | OG9774-2_Au3 (88.89%) |
| 1396 | NA | NA | NA | NA | OG7071-1_Au3 (50.00%) | OG7530-1_Au3 (90.94%) | OG9632-1_Au3 (43.96%); OG9632-2_Au3 (36.21%); OG9632-3_MF1 (1.22%) | NA |
| 1440 | NA | NA | NA | NA | OG7071-1_Au3 (96.67%) | NA | OG9632-1_Au3 (85.29%) | NA |
| 1305 | NA | NA | NA | NA | NA | NA | OG9632-1_Au3 (0.04%); OG9632-2_Au3 (82.57%) | OG9774-1_Au3 (87.96%) |
| 1459 | NA | NA | OG4974-1_Au3 (26.09%); OG4974-2_Au3 (26.09%) | NA | OG7071-1_Au3 (91.25%) | NA | NA | OG9774-2_Au3 (28.57%) |
| 1239 | NA | NA | NA | NA | NA | OG7530-2_Au3 (99.43%) | NA | OG9774-2_Au3 (91.02%) |
| 1422 | bE2_Au3 (100.00%) | bW2_Au3 (100.00%) | NA | NA | NA | OG7530-1_Au3 (90.10%) | NA | OG9774-2_Au3 (76.92%) |
| 1414 | NA | NA | NA | NA | OG7071-2_Au3 (100.00%) | NA | OG9632-2_Au3 (78.99%) | NA |
| 1441 | NA | NA | OG4974-1_Au3 (47.06%) | NA | OG7071-2_Au3 (92.00%) | OG7530-1_Au3 (89.51%); OG7530-2_Au3 (0.13%) | NA | NA |
| 1026 | NA | NA | NA | NA | OG7071-1_Au3 (92.86%) | NA | NA | NA |
| 1432 | NA | NA | OG4974-1_Au3 (32.50%); OG4974-2_Au3 (35.00%) | NA | NA | NA | OG9632-1_Au3 (83.87%) | OG9774-1_Au3 (57.78%) |
| 1405 | NA | NA | OG4974-2_Au3 (81.25%) | NA | OG7071-2_Au3 (80.00%) | NA | OG9632-1_Au3 (85.08%) | NA |
| 1449 | NA | NA | OG4974-1_Au3 (80.00%) | NA | OG7071-1_Au3 (87.50%) | NA | NA | NA |
| 1046 | NA | NA | OG4974-2_Au3 (95.17%) | OG5363-1_Au3 (93.15%) | OG7071-1_Au3 (93.43%) | NA | NA | NA |
| 1375 | NA | NA | OG4974-1_Au3 (88.21%) | NA | NA | NA | NA | OG9774-2_Au3 (93.78%) |
| 1317 | NA | NA | NA | OG5363-1_Au3 (90.15%) | OG7071-2_Au3 (87.23%) | NA | NA | OG9774-2_Au3 (68.18%) |

| | | | | | | | | |
|---|---|---|---|---|---|---|---|---|
| 1107 | NA | NA | NA | OG5363-1_Au3 (87.50%) | OG7071-1_Au3 (89.53%) | OG7530-1_Au3 (0.69%); OG7530-2_Au3 (88.97%) | OG9632-1_Au3 (50.00%); OG9632-2_Au3 (30.00%) | NA |
| 1217 | NA | NA | NA | NA | NA | OG7530-1_Au3 (21.54%); OG7530-2_Au3 (70.75%) | OG9632-2_Au3 (87.65%) | OG9774-2_Au3 (15.74%) |
| 1091 | NA | NA | OG4974-1_Au3 (100.00%) | NA | OG7071-1_Au3 (88.54%); OG7071-2_Au3 (7.64%) | OG7530-1_Au3 (95.11%) | OG9632-1_Au3 (74.51%) | OG9774-2_Au3 (71.90%) |
| 1070 | NA | NA | OG4974-2_Au3 (86.70%) | NA | NA | OG7530-2_Au3 (85.62%) | OG9632-1_Au3 (0.12%); OG9632-2_Au3 (85.66%) | OG9774-2_Au3 (73.74%) |
| 1048 | NA | NA | NA | OG5363-1_Au3 (92.31%); OG5363-2_Au3 (5.13%) | OG7071-1_Au3 (23.33%); OG7071-2_Au3 (61.11%) | OG7530-2_Au3 (89.53%) | OG9632-1_Au3 (8.06%); OG9632-2_Au3 (63.84%); OG9632-3_MF1 (7.33%) | OG9774-1_Au3 (34.53%); OG9774-2_Au3 (12.66%) |
| 1103 | bE2_Au3 (100.00%) | bW2_Au3 (100.00%) | OG4974-1_Au3 (16.67%) | OG5363-1_Au3 (97.73%) | OG7071-1_Au3 (85.76%) | OG7530-2_Au3 (87.22%) | OG9632-2_Au3 (54.55%) | OG9774-1_Au3 (56.64%) |
| 1057 | bE2_Au3 (99.81%) | bW2_Au3 (99.81%) | NA | NA | NA | OG7530-1_Au3 (88.70%) | OG9632-1_Au3 (58.96%); OG9632-2_Au3 (19.76%); OG9632-3_MF1 (3.45%) | OG9774-1_Au3 (75.90%) |
| 1081 | NA | NA | OG4974-1_Au3 (94.50%) | OG5363-1_Au3 (90.28%) | OG7071-1_Au3 (82.77%); OG7071-2_Au3 (4.87%) | OG7530-1_Au3 (96.72%) | OG9632-1_Au3 (42.08%); OG9632-2_Au3 (27.23%); OG9632-3_MF1 (8.42%) | OG9774-1_Au3 (69.83%); OG9774-2_Au3 (14.43%) |
| 1404 | NA | NA | OG4974-1_Au3 (93.94%) | NA | NA | NA | OG9632-2_Au3 (80.28%) | NA |
| 1316 | NA | NA | OG4974-1_Au3 (50.00%) | NA | OG7071-1_Au3 (86.94%) | OG7530-1_Au3 (93.18%) | OG9632-2_Au3 (76.92%) | OG9774-2_Au3 (78.95%) |
| 1037 | bE1_Au3 (99.77%) | bW1_Au3 (99.77%) | OG4974-1_Au3 (37.35%); OG4974-2_Au3 (33.73%) | NA | OG7071-1_Au3 (77.37%); OG7071-2_Au3 (7.89%) | OG7530-1_Au3 (26.49%); OG7530-2_Au3 (57.30%) | OG9632-1_Au3 (41.00%); OG9632-2_Au3 (34.56%); OG9632-3_MF1 (3.98%) | OG9774-2_Au3 (74.71%); OG9774-3_LFNJM1 (0.94%) |
| 1115 | bE2_Au3 (100.00%) | bW2_Au3 (100.00%) | OG4974-2_Au3 (34.29%) | OG5363-1_Au3 (96.61%) | NA | OG7530-1_Au3 (63.34%); OG7530-2_Au3 (24.83%) | NA | OG9774-2_Au3 (94.08%) |
| 1059 | bE1_Au3 (35.33%); bE2_Au3 (64.29%) | bW1_Au3 (36.08%); bW2_Au3 (63.92%) | OG4974-1_Au3 (36.36%); OG4974-2_Au3 (45.45%) | NA | OG7071-2_Au3 (86.67%) | OG7530-1_Au3 (18.01%); OG7530-2_Au3 (77.57%) | OG9632-1_Au3 (89.47%) | OG9774-1_Au3 (75.39%); OG9774-2_Au3 (4.99%) |
| 1069 | NA | NA | OG4974-2_Au3 (37.50%) | OG5363-1_Au3 (95.71%) | OG7071-1_Au3 (95.60%) | OG7530-2_Au3 (96.39%) | NA | OG9774-2_Au3 (86.84%) |
| 1349 | NA | NA | NA | NA | OG7071-1_Au3 (73.95%); OG7071-2_Au3 (18.29%) | NA | OG9632-1_Au3 (70.00%) | NA |
| 1080 | bE1_Au3 (61.09%); bE2_Au3 (38.91%) | bW1_Au3 (61.09%); bW2_Au3 (38.63%) | OG4974-1_Au3 (71.33%); OG4974-2_Au3 (19.33%) | OG5363-1_Au3 (85.56%) | OG7071-1_Au3 (79.77%); OG7071-2_Au3 (5.78%) | OG7530-1_Au3 (17.39%); OG7530-2_Au3 (68.48%) | OG9632-1_Au3 (47.06%); OG9632-2_Au3 (28.68%); OG9632-3_MF1 (1.47%) | OG9774-1_Au3 (78.20%) |
| 1469 | NA | NA | NA | NA | NA | NA | NA | NA |
| 1073 | NA | NA | NA | NA | NA | NA | NA | NA |
| 1370 | NA | NA | NA | NA | NA | NA | NA | NA |
| 1423 | NA | NA | NA | NA | OG7071-1_Au3 (33.33%) | NA | NA | NA |
| 1431 | NA | NA | NA | NA | NA | NA | NA | NA |

| Au3 (?) |
| --- |
| Lack of evidence |
| Lack of evidence |
| Lack of evidence |
| Lack of evidence |
| Lack of evidence |
| Lack of evidence |
| Lack of evidence |
| Lack of evidence |
| Lack of evidence |
| Lack of evidence |
| Lack of evidence |
| Lack of evidence |
| Yes |
| Lack of evidence |
| Likely yes |
| Lack of evidence |
| Lack of evidence |
| Lack of evidence |
| Lack of evidence |
| Yes |
| Likely yes |
| Likely yes |
| Likely yes |
| Likely yes |
| Likely yes |
| Lack of evidence |
| Lack of evidence |
| Lack of evidence |
| Lack of evidence |
| Lack of evidence |

Note: Summary of diagnostic results for sequenced samples. Columns bE, bW, OG4974, OG5363, OG7071, OG7530, OG9632, and OG9774 each contain diagnostic results for their respective markers; the sequence name in each cell and the associated percentage represent the best-matching reference ID in the reference database and the corresponding proportion of all amplicons under that marker. The Au3(?) column provides the overall conclusion. Samples with confirmatory diagnostic results are highlighted in green, and individual markers with any non-Au3 results are highlighted in colour. The table legend explains each column and the colour coding.

| |
| --- |
| Lack of evidence |
| Lack of evidence |
| Lack of evidence |
| Lack of evidence |
| Lack of evidence |
| Lack of evidence |
| Lack of evidence |
| Lack of evidence |
| Lack of evidence |
| Lack of evidence |
| Lack of evidence |
| Lack of evidence |
| Lack of evidence |
| Lack of evidence |
| Lack of evidence |
| Lack of evidence |
| Lack of evidence |
| Lack of evidence |
| Lack of evidence |
| Lack of evidence |
| Lack of evidence |
| Lack of evidence |
| Lack of evidence |
| Lack of evidence |
| Lack of evidence |
| Lack of evidence |
| Yes |
| Lack of evidence |
| Lack of evidence |
| Lack of evidence |
| Lack of evidence |
| Lack of evidence |
| Lack of evidence |
| Lack of evidence |
| Lack of evidence |
| Lack of evidence |

| |
| --- |
| Yes |
| Lack of evidence |
| Likely yes |
| Likely yes |
| Likely yes |
| Likely yes |
| Likely yes |
| Likely yes |
| Lack of evidence |
| Likely yes |
| Likely yes |
| Yes |
| Likely yes |
| Yes |
| Lack of evidence |
| Likely yes |
| Lack of evidence |
| Lack of evidence |
| Lack of evidence |
| Lack of evidence |
| Lack of evidence |
