## Supplementary figures and images for "Strain level diagnostics of a key forest pathogen from complex environmental DNA samples at scale"

### SFig1

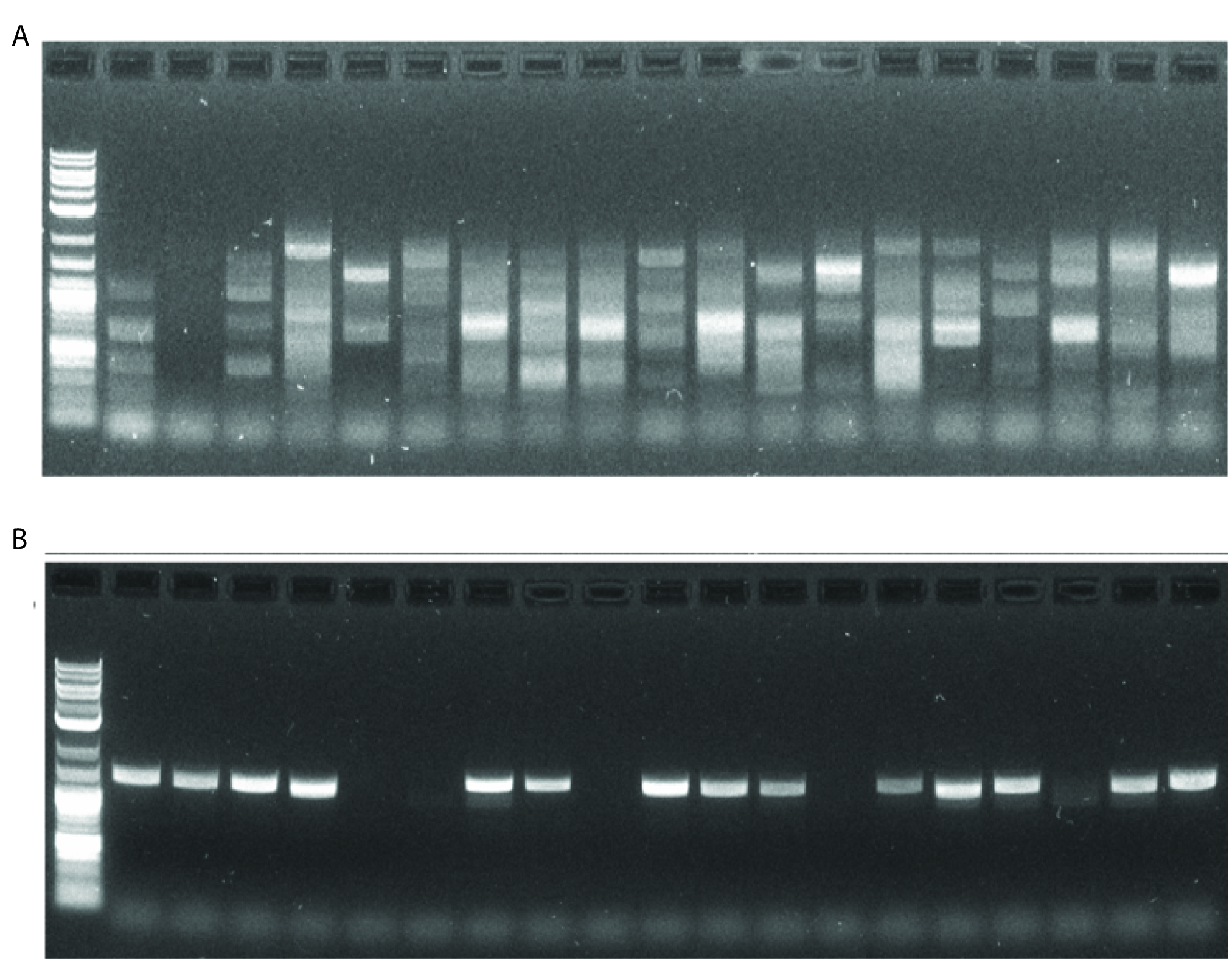
