## Supplemental methods and results for "Strain level diagnostics of a key forest pathogen from complex environmental DNA samples at scale"

**DXE-1700 automated eDNA sampler**

The DXE-1700 is an automated active air sampling system designed for the unattended collection of airborne environmental DNA (eDNA) samples. The system operates at an airflow rate of approximately 190 L min^⁻¹^ and uses a filter free sampling architecture in which airborne material is captured directly into standard 2 mL laboratory vials. This configuration eliminates the need for membrane filter handling and facilitates rapid sample recovery and processing using conventional laboratory workflows.

The sampler incorporates 14 independent sampling positions, allowing up to two weeks of unattended daily sampling, or alternative sampling schedules according to experimental requirements. Sampling can also be operated continuously, with individual sample vials able to be removed and replaced without interrupting operation. This enables flexible sampling regimes, including repeated short duration collections and extended continuous monitoring.

Components within the air path are removable to facilitate rapid cleaning and decontamination between sampling deployments. An integrated touchscreen interface provides control and status information and is designed to allow operation by personnel without specialist technical training.

The DXE-1700 is integrated into a ruggedized Pelican Air 1557 case for weatherproof field deployment and secure shipping and transport between monitoring sites. The assembled unit has an approximate mass of 6.5 kg.

The sampler has a nominal power requirement of 25 W (approximately 2 A at 12 V DC) and can operate from 240 V AC, 12 V DC, or 24 V DC power sources, with the system operating internally at a nominal 12 V DC. This power flexibility supports deployment in both fixed infrastructure and remote field environments where mains electricity, battery systems, or other low voltage power sources may be used.

**TraceFX logistics and data management system**

TraceFX is a sample logistics and traceability system developed by Data Effects to support the collection, identification and transport of environmental samples from distributed field monitoring systems. The system integrates a mobile application with barcode based sample identification and postal logistics, providing a consistent workflow from sample collection in the field through to receipt for laboratory processing.

At the point of sample collection, TraceFX links the monitoring system, individual sample vials and shipping container using unique identifiers. The sampler and Australia Post shipping bag are scanned before each shipment, followed by scanning of each individual sample vial placed in the shipment. The system checks identifiers during the process and provides alerts where an incorrect or duplicate barcode is scanned, reducing the potential for sample identification and handling errors.

TraceFX records shipment and sample information, including postal tracking details and collection notes, and captures the Australia Post lodgement receipt as part of the shipment record. Previous shipments can subsequently be reviewed through the application, providing a readily accessible history of sample movements.

The system provides a practical chain of custody for samples collected from distributed or remote monitoring sites, while allowing samples to enter established postal and laboratory workflows without requiring specialist logistics infrastructure. By linking field collection, sample identification and shipment information, TraceFX improves sample traceability and provides a structured digital record that can support downstream laboratory information management and bioinformatics workflows.

**Data visualization and online surveillance portal**

Data Effects developed an online data portal to provide near real time visualization of diagnostic results from the airborne eDNA surveillance network. Laboratory results were transferred to the portal via API as they became available, allowing surveillance outcomes to be displayed without requiring manual data entry or reporting. The portal provides a spatial view of surveillance sites across Australia, with site level information available by selecting individual locations.

The portal was designed to accommodate different biosecurity and reporting requirements across Australian jurisdictions. Where surveillance data could be publicly released, diagnostic results were published to the portal in near real time. Where jurisdictional requirements required data to remain confidential, results were withheld from public display. For example, the surveillance site in Western Australia is represented as grey locations on the public map, with detection data retained securely and mechanisms established to report detections directly to the Department of Primary Industries and Regional Development (DPIRD) through the Chief Plant Protection Officer.

Data security controls were implemented to ensure that information subject to jurisdictional reporting restrictions could not be inadvertently exposed through the public portal. Multiple levels of access control and data redundancy were incorporated to maintain separation between public and confidential datasets and provide resilience against data loss or system failure.

The portal provides both a network level overview and detailed site level visualization. Users can view the location and status of surveillance sites across the network and, where data can be publicly reported, access diagnostic results alongside associated environmental observations. This provides a practical interface for communicating surveillance outcomes, identifying emerging detections and integrating diagnostic information with environmental conditions across the monitoring network.

This approach allowed a single surveillance platform to support both transparent, near real time public reporting and the more stringent confidentiality and notification requirements associated with regulated plant biosecurity information.

**Evaluation of DNA extraction efficiency**

### To evaluate DNA extraction efficiency from spore trap samples, a performance comparison was conducted between the proprietary protocol used by the commercial service from SARDI Molecular Diagnostics (Urrbrae, SA, Australia; Ophel-Keller et al., 2008) and the DNeasy Plant Mini Kit (Qiagen, Hilden, Germany). The methods were compared by assessing quantitative detection of 5000 *Puccinia striiformis* f. sp. *tritici* rust spores spiked into 2mL capture tubes containing glass beads using a spore suspension in 3M^TM^ Novec^TM^ 7000 Engineered Fluid. Rust spores were chosen due to reported challenges in DNA extraction associated with their thick cell walls (12). For the DNeasy Plant Mini Kit, DNA was extracted using the manufacturer’s instructions with the following changes: initial cell disruption (6500rpm x 45s [x2], Precellys Evolution, Bertin Technologies), followed by a 1-minute spin at 6000 x g prior to addition of 4 ul of RNaseA. The method subsequently followed manufacturer’s instructions, omitting the QIAshredder step. An exogenous internal control, added to the respective extraction buffer was used in both methods to further monitor extraction efficiency and PCR inhibition. Extracted DNA was tested using qPCR assays targeting *Puccinia striiformis* f. sp. *tritici* (rust assay) and the internal control. Cycle threshold (Ct) values obtained from samples containing 5,000 *P. striiformis* f. sp. *tritici* spores were used to compare DNA extraction methods.

The rust assay Ct values were analysed using a linear model with DNA extraction method included as a fixed effect. The internal control assay Ct values were analysed separately to assess extraction recovery and potential inhibition. Statistical analyses were performed in R using the lm() function from the stats package. Model assumptions were assessed by examination of residual diagnostic plots and a Shapiro-Wilk test of residual normality. Statistical significance was determined at p < 0.05.

To account for differences in final elution volume between extraction methods (160 µL for the SARDI method and 80 µL for the Qiagen method), extraction efficiency was additionally assessed using volume-corrected recovery estimates. Relative DNA recovery was calculated as (2^-Ct^ x elution volume), assuming identical input material and PCR efficiency between methods. Recovery estimates were calculated for both rust and internal control DNA.

Assay repeatability was assessed using five replicate measurements for each treatment. For each extraction method, the mean Ct value, standard deviation (SD), and coefficient of variation (CV%) were calculated. Repeatability was considered acceptable when replicate measurements showed low variability and CV values were below 5%.

**Supplemental results**

**Evaluation of DNA extraction efficiency**

No significant difference was detected between the Qiagen and SARDI methods (F = 0.008, p = 0.931) for the DNA extraction from 5000 *Puccinia striiformis* f. sp. *tritici* spores measured using the Rust assay, demonstrating equivalent performance of the two extraction methods under the conditions tested. The estimated mean Ct values were 29.49 and 29.55 for the Qiagen and SARDI methods, respectively. Residuals met the assumption of normality (Shapiro-Wilk test: W = 0.973, p = 0.916).

Similar results were observed for the exogenous internal extraction control, with mean Ct values of 16.47 and 16.34 for the Qiagen and SARDI methods, respectively. The close agreement between extraction methods for both the rust target and internal control indicates consistent qPCR performance and DNA recovery across replicates. However, the two extraction methods differed in final elution volume, with DNA eluted in 80 µL for the Qiagen method and 160 µL for the SARDI method. As equivalent Ct values were obtained despite the two-fold greater dilution of the SARDI extracts, the results indicate greater total DNA recovery by the SARDI extraction method. Consistent with this interpretation, relative DNA recovery (2^-Ct^ × elution volume) was 1.5-fold and 1.7-fold higher for the SARDI method than for the Qiagen method for the rust target and exogenous internal extraction control assays, respectively. The SARDI method was thereby used for all environmental samples in this study.

Replicate measurements were highly consistent within each extraction method. Mean Ct values were 29.49 (SD = 1.40; CV = 4.75%) for the Qiagen extraction method and 29.55 (SD = 0.49; CV = 1.67%) for the SARDI extraction method. For the internal control assay, mean Ct values were 16.47 (SD = 1.25; CV = 7.61%) and 16.34 (SD = 0.06; CV = 0.39%) for the Qiagen and SARDI methods, respectively.
